# High-resolution map of *TAFAZZIN* variant effects utilizing pooled CRISPR-Prime technology

**DOI:** 10.64898/2026.12.22.776078

**Authors:** Carmela Serio Carrero, Kevin R. Brown, Patricia Mero, Sanna N. Masud, Dong-Kyu Kim, Nicholas Garrido, Olga Sizova, Kamaldeep Aulukh, Reid A. Brewer, Adrian Granda Farias, Elham Ghorbanpour, Anna Ivakine, Evan Chu, Xiaopu Zhou, Genevieve C. Sparagna, Stephen W. Scherer, Evgueni A. Ivakine, Jason Moffat

## Abstract

Pathogenic variants in *TAFAZZIN*, a gene that encodes a mitochondrial phospholipid transacylase required for cardiolipin remodelling, cause Barth Syndrome (BTHS)^1^. However, the functional consequences of sequence variation within *TAFAZZIN* remain poorly resolved. We implemented a pooled saturation prime editing strategy to quantify variant-associated effects, first targeting the exon encoding the catalytic region then scaling to examine the remaining 10 exons of *TAFAZZIN*. Our results distinguish expected loss-of-function from synonymous variants and are correlated with both reported clinical annotations and computational variant-effect predictors. Variant installation with prime editing revealed sequence constraints surrounding the conserved HX_4_D catalytic motif encoded in exon 2 together with position-specific tolerance to individual amino acid substitutions. Extending this approach across all coding exons resulted in fitness measurements for 4,055 variants and revealed spatially heterogenous sequence constraints across *TAFAZZIN*, including distinct patterns within catalytic, targeting, membrane-associated and alternatively spliced regions. Using probabilistic modelling, we render quantitative measurements into BS3/PS3 evidence strength categories under the ACMG/AMP framework^2-4^, converting large-scale phenotypic scores into an interpretable resource to support variant interpretation efforts. Furthermore, fitness effects observed following installation of 727 exon 2 variants in *TAFAZZIN* were largely suppressed through inhibition of ABDH18, whose perturbation is known to suppress loss-of-function *TAFAZZIN* phenotypes. Lastly, we find that the pooled saturation Prime editing results correlate with similar results for *TAFAZZIN* using homology-directed repair, the standard approach in endogenous variant effect mapping. Together, these results demonstrate the utility of saturation prime editing coupled with proliferation-based readouts for high-throughput mapping of variant function.

## MAIN

Barth syndrome (BTHS) is an X-linked recessive disorder caused by pathogenic variants in *TAFAZZIN*, which encodes a phospholipid transacylase required for cardiolipin remodelling^1,5^. Loss of *TAFAZZIN* disrupts cardiolipin remodeling and composition in cells and tissues, producing a clinically heterogeneous syndrome characterized by cardiomyopathy, skeletal myopathy, neutropenia and growth abnormalities^1^. Reported pathogenic variants span the entirety of the *TAFAZZIN* coding sequence, with no obvious mutational hotspots. Approximately 30% of reported *TAFAZZIN* variants remain poorly characterized and are classified as variants of uncertain significance (VUS; **Supplemental Table 1**). Additionally, thousands of potential coding variants have yet to be observed in patients, leaving their functional effects unknown. Genetic mutations may affect distinct molecular properties, including catalytic activity, protein stability, mitochondrial targeting, membrane association, transcript processing and isoform usage, such that different sequence changes can produce divergent cellular consequences^6,7^. The diffuse mutational landscape and incomplete characterization of genetic variation hinder BTHS diagnosis and limit the clinical interpretability of newly identified *TAFAZZIN* variants^8^. Thus, a systematic map linking *TAFAZZIN* sequence variation to experimentally measured phenotypes would help catalogue sequence constraints underlying *TAFAZZIN* biology and provide a reference for interpreting both existing and newly identified variants.

Multiplexed assays of variant effects (MAVEs) provide an opportunity to experimentally interrogate genotype-to-phenotype relationships at scale^9^. Saturation genome editing (SGE) extends this framework by introducing mutations within endogenous genomic contexts, preserving local regulatory and chromatin environments^10^. Prime editing (PE) enables precise, endogenous DNA modification, including targeted insertions, deletions, and all possible nucleotide substitutions^11-13^. A number of MAVEs have been created to map variant effects for specific disease genes such as *BRCA1*^14^, *BRCA2*^15,16^, *DDX3X*^17^, *RAD51C*^18^, *SMARCB1*^19^, *MLH1*^19^, and *ATM*^20^, and more broadly looking at variant effects ^21,22^. PE-based mutagenesis approaches have demonstrated advantages over other precision methods, including fewer editing byproducts than homology-directed repair and greater control over editing outcomes than base editors^23^. Coupled with a scalable phenotypic readout, multiplexed saturation prime editing (SPE) screens using prime editing guide RNA (pegRNA) libraries enable quantitative assessment of thousands of variants in parallel. *TAFAZZIN* deficiency produces both cardiolipin abnormalities and a reproducible proliferative phenotype in most cell lines, including HAP1 cells, enabling cellular fitness to be used as a quantitative readout in SPE^24,25^.

In this study, we establish a pooled SPE approach for endogenous variant-effect mapping of *TAFAZZIN*. We first benchmark our approach within exon 2, which encodes the highly conserved HX_4_D catalytic region^26^, identify amino-acid-specific patterns of sequence constraint and validate pooled fitness measurements using individually isolated variants. The approach was extended across all coding exons of *TAFAZZIN* to assess a total of 4,055 TAFAZZIN variants impacting more than 88% of all amino acid positions. Probabilistic modelling was used to translate fitness readouts into BS3/PS3 evidence strength categories under the ACMG/AMP framework for variant interpretation^2,3,27^, providing a quantitative reference for the majority of known and previously uncharacterized *TAFAZZIN* variants. Furthermore, chemical genetics was used to measure the *TAFAZZIN* variant landscape that is positively influenced by pharmacological inhibition of the gene product of *ABDH18*, a genetic suppressor of *TAFAZZIN* mutant phenotypes^28^.

## RESULTS

### An SPE platform for modelling TAFAZZIN^ex2^ variant effects

Pathogenic *TAFAZZIN* variants are associated with a reduction in mature cardiolipin (CL) and consequent increase in the precursor monolysocardiolipin (MLCL), along with other cellular phenotypes^28,29^. The elevated MLCL/CL ratio is a hallmark of BTHS and is commonly used as a diagnostic marker for the disease^30,31^. *TAFAZZIN*-deficient HAP1 cells closely recapitulate this biochemical phenotype, while also displaying different cellular phenotypes including a strong proliferation defect^25,28^. Due to the shared biochemical and cellular phenotypes, and the observation that *TAFAZZIN* is a selectively essential gene in large-scale dependency screens ^24,25^, we reasoned that cellular fitness would serve as a scalable proxy for *TAFAZZIN* function. We thus engineered a HAP1 cell line stably and constitutively expressing the prime editor PEmax (HAP1-PEmax) as the basis of our SPE system^23^. This model also harbors an inactivating 13bp deletion in *MLH1*, as disruption of this mismatch repair gene has been shown to increase prime editing efficiency ^23,32^. Editing activity in HAP1-PEmax cells was evaluated by quantifying CD47 cell surface expression following installation of a CD47^K74*^ mutation (i.e. STOP). Over time, we observed the proportion of edited cells progressively accumulating to ∼86% over 32 days (**see EDF 1**), confirming continued editing in models constitutively expressing both prime editor and pegRNA, and providing conditions adequate for fitness screens ^19,21^.

*TAFAZZIN* encodes a 292 amino acid (aa) protein with several annotated sequence features including a 19aa transmembrane helix in exon 1, conserved 6aa acyltransferase HX_4_D catalytic motif in exon 2, two mitochondrial targeting sequences on exons 3 and 8 (11aa and 35aa, respectively), and a 17aa membrane-associated region on exon 9^26^ (**Figure 1A**). *TAFAZZIN* is also alternatively spliced (**EDF 2**)^33-38^. We initially focused on exon 2 of *TAFAZZIN* to test our pooled SPE approach, as it contains the highly conserved HX_4_D catalytic region whose perturbation would be expected to result in a fitness effect^26^. Furthermore, several pathogenic or likely pathogenic (P/LP) variants have been clinically reported in this region and would be expected to cause fitness effects (e.g. Y51*, I54N, H69Q, D74E, D75N) (**Supplemental Table 1**). We therefore designed an exon 2-specific library of engineered prime-editing guide RNAs (epegRNAs), incorporating the tevopreQ1 stabilizing 3’ extension cap^39^. Reverse transcriptase template (RTT) and primer binding site (PBS) lengths were selected to reflect empirically optimized parameters (**EDF 3A**)^39,40^ and included PAM-destroying synonymous changes where possible (37% of pegRNAs, **Supplemental Table 2**)^40,41^. The exon 2 library encoded all possible amino acid changes within the *TAFAZZIN* exon 2 coding sequence, in addition to all single nucleotide changes within 20bp of surrounding intronic sequence, using three editing approaches: (i) single nucleotide changes across all mutational space; (ii) three nucleotide edits of the entire codon; and (iii) deletion of the entire codon (**EDF 3A,3B**). For robustness, two to three redundant epegRNAs encoding the same amino acid change were included based on the available sgRNA target sites, always installing the most frequently used human codons (**EDF 3C, Supplemental Table 2**).

**Figure 1:**
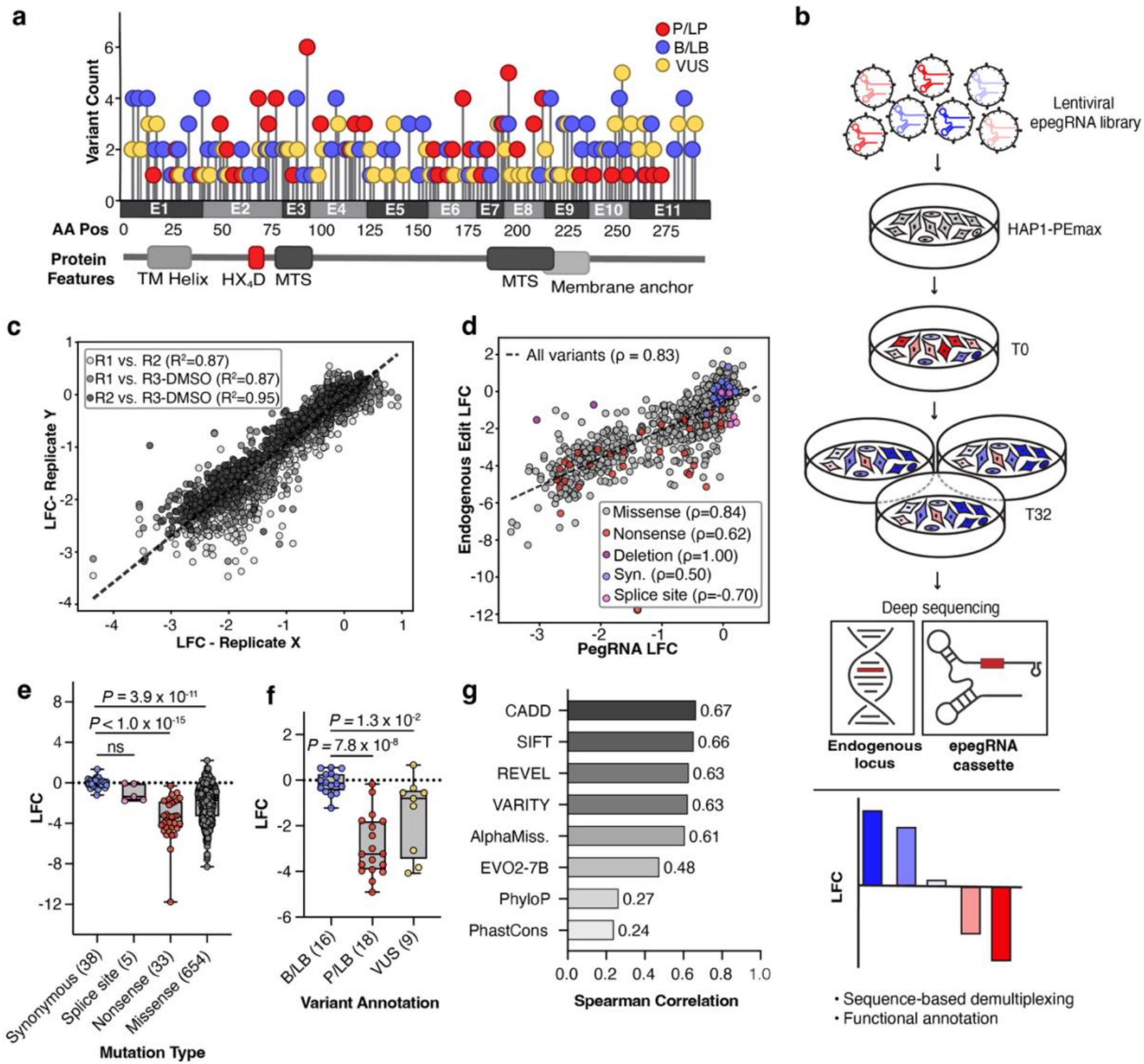
Evaluating Saturation Prime Editing with a pooled lentiviral library targeting TAFAZZIN exon 2. a, Top: Known, patient-derived variants from the TAFAZZIN Gene Variants Database (https://www.barthsyndrome.org/research/tafazzindatabase.html) are illustrated on the TAFAZZIN gene and protein structure. Pathogenic (P), likely pathogenic (LP) and variants of uncertain significance (VUS) are shown as lollipops. Bottom: annotated functional regions of TAFAZZIN protein. b, Schematic of the pooled PE workflow, from lentiviral transduction of exon-specific libraries into HAP1-MLH1-/- cells, puromycin selection of the infected population (T0), and in vitro culture for 32 days. Both endogenous variants and pegRNA abundance were read out by next-generation sequencing, and functional consequences of each variant were assessed by computing the log2( fold-change ) from end-point to T0. c, Measurement of the change in pegRNA abundance (LFC) is highly reproducible between experimental replicates. d, High concordance in normalized LFC between measurements of variant pegRNA and endogenous sequence abundance over time across different variant types. Spearman correlation indicated in parentheses. e, Significantly greater depletion of nonsense and missense variant types across exon 2 compared to synonymous variants reflects the overall functional impact of these mutations. Box plots show the median, upper and lower quartiles; whiskers represent 1.5 × interquartile range (IQR). Individual data points are shown; significance determined by one-way ANOVA followed by Dunnett’s multiple comparisons post-hoc test comparing each variant group to the synonymous group. f, Distribution of LFC values for benign/likely benign variants (B/LB), P/LP variants, and VUS. Box plots show the median, upper and lower quartiles; whiskers represent 1.5 × IQR. Individual data points are shown; significance determined by one-way ANOVA followed by Dunnett’s multiple comparisons post-hoc test comparing each variant class to the B/LB group. g, Correlation between the functional score (LFC) across exon 2 variants, and eight commonly used variant effect predictors. Spearman correlation is indicated to the right of each bar.

The exon 2-specific library was introduced into HAP1-PEmax cells at low multiplicity of infection (MOI), and following prolonged growth selection, variant abundance was quantified by sequencing the endogenous *TAFAZZIN* locus, as well as the integrated epegRNA cassette, at baseline and endpoint. Variant effects were quantified as log_2_(fold-change) (LFC) values (**Fig. 1B**). This sequencing strategy enabled comparison of successfully installed endogenous alleles with epegRNA cassette abundance. The exon 2 library included 2,494 epegRNAs, with an average of 28.4 constructs targeting each amino acid position (**EDF 3B**, **Supplemental Table 2**), representing 96.3% saturation of all possible variants. At the endogenous locus, 96.1% of programmed variants were detectable with one or more reads at T0. However, after stringent filtering for both read depth and construct performance, we focused on the 60.4% of the encoded edits detectable by at least 20 normalized reads, a threshold required to provide robust analysis of variant depletion (**Supplemental Tables 3 and 4**, see supplemental methods for threshold determination). This variant set included 83.5%, 90.5%, and 80.5% of all programmed missense, synonymous, and nonsense variants, respectively (**EDF 3D**). All possible exon 2 residues were mutated at least once, and 25 of 44 possible codons were completely saturated.

The proportion of total edited reads increased over time due to constitutive expression of PEmax and individual epegRNAs, rising from 19.3% at the initial timepoint, to 30.3% at endpoint (**EDF 3E**). Allowing edited alleles to accumulate over the course of the screen has the benefit of improving signal-to-noise ratios in sequencing readouts, facilitating the estimation of variant fitness ^19,21^. Fitness measurements were highly concordant between three individually infected screens, with pairwise R^2^ values ranging from 0.87-0.95 (**Figure 1C, Supplemental Table 5**). Normalized endogenous and epegRNA-derived scores also showed substantial agreement, with an overall Spearman correlation of 0.83 (**Figure 1D**). Missense variants were highly correlated (r = 0.84), while synonymous and nonsense variants displayed more modest correlations (synonymous r = 0.50, nonsense r = 0.62) (**Figure 1D**). While these correlations indicate a broad agreement between the two different modalities across variant types, we note that the dynamic range is much greater when measuring the change in abundance by endogenous sequencing. This is as that we are able to filter out the wild-type reads in the endogenous sequencing emanating from the non-edited population, and focus entirely on the signal produced by the installed edits. Additionally, epegRNA-derived synonymous LFCs strongly clustered near zero, while normalized endogenous-derived scores displayed a slight positive skew, likely reflecting residual variant-specific differences in editing kinetics (**Figure 1D**). Overall, variant classes showed distinct fitness distributions. Missense and nonsense variants were significantly depleted relative to synonymous variants (nonsense *p* < 1.0e-15, missense *p* < 3.9e-11, one-way ANOVA followed by Dunnett’s multiple comparisons test) (**Figure 1E**). These distributions are consistent with the expected functional consequences of each variant class, supporting the ability of pooled SPE to distinguish functionally disruptive variants from neutral variants.

We next benchmarked SPE-derived LFCs against independent variant annotations. Both reported pathogenic or likely pathogenic variants (P/LP), and variants of uncertain significance (VUS) within exon 2, significantly depleted compared to benign or likely benign variants (P/LP *p* = 7.8e-8, VUS *p* = 1.3e-2, one-way ANOVA followed by Dunnett’s multiple comparisons test, **Figure 1F**). Where VUS showed greater variance across the range of measured fitness effects compared to P/LP variants (**Figure 1F**). Fitness scores also correlated with commonly used computational variant-effect predictors, with the strongest associations observed for CADD (r = 0.67), SIFT (r = 0.66), REVEL (r = 0.63), VARITY (r = 0.63), AlphaMissense (r = 0.61) and EVO2-7B (r = 0.48), and weaker associations with conservation-based metrics such as PhyloP (r = 0.27) and PhastCons (r = 0.24) (**Figure 1G, Supplemental Table 6**). Taken together, these findings support cell fitness as a measure to approximate *TAFAZZIN* variant effects, consistent with known clinical annotations and established computational predictors.

### Fitness screens reveal sequence constraints within the catalytic region of TAFAZZIN

Variant effects across exon 2 showed marked heterogeneity, both across positions and among different substitutions at the same position (**Figure 2A**). Further comparison with AlphaMissense predictions revealed a similar overall pattern of predicted and experimentally measured scores, although AlphaMissense pathogenicity scores were consistently greater than experimentally derived fitness LFCs (**Figure 2A**), in agreement with reported overcalling of variant pathogenicity by the model ^42,43^.

**Figure 2:**
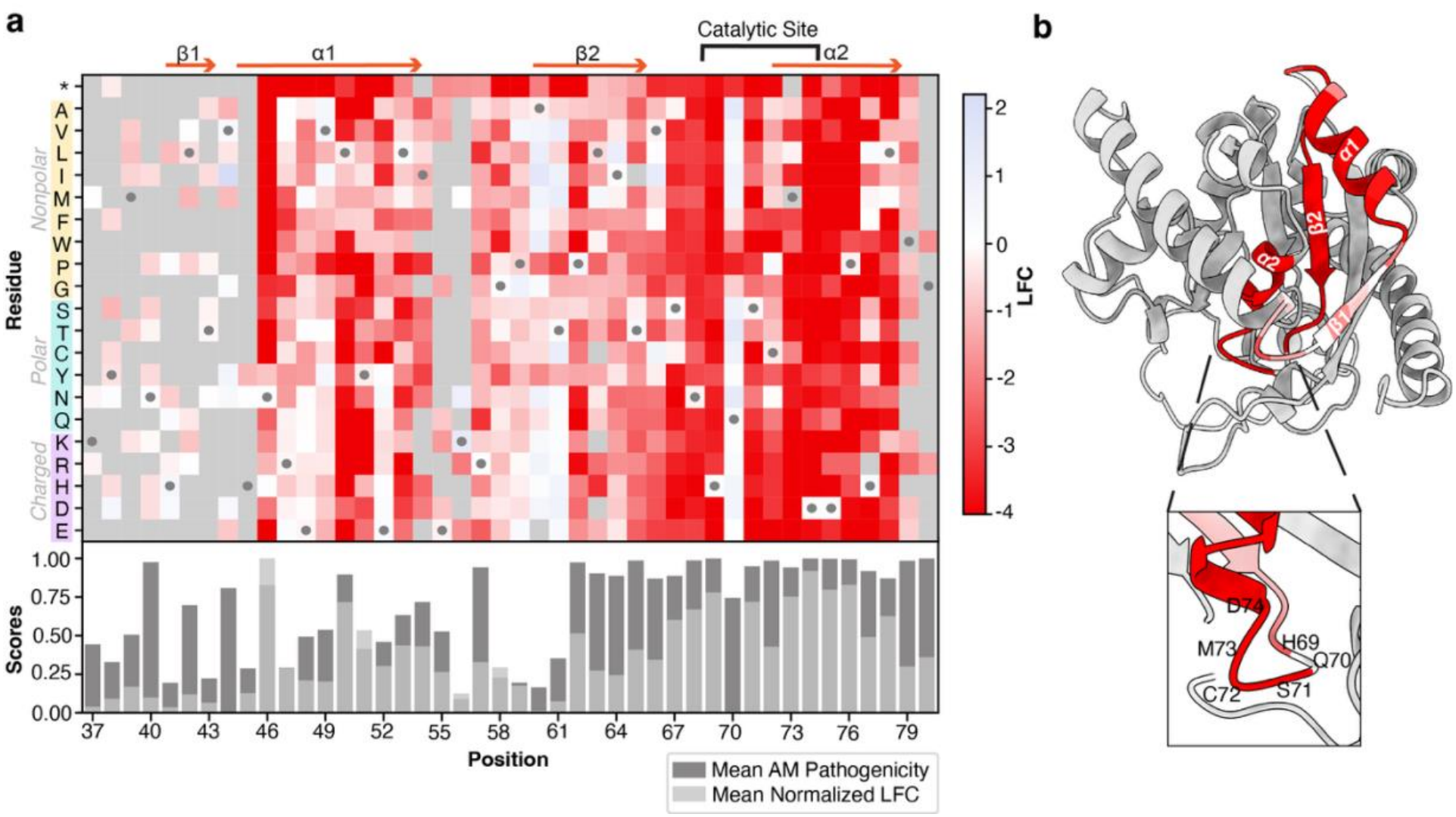
Variant effects on cellular fitness for TAFAZZIN exon 2. a, Top: variant effect map for all exon 2 variants based on endogenous sequence-derived LFC. Annotated protein features are shown above the map in orange. Colour scale shows depletion in red and enrichment in blue. Nonsense variants are shown across the top row (*); synonymous changes are displayed with a grey dot. Bottom: Average per-position LFC, inverted and rescaled to show deleteriousness as 1 and dispensability as 0 (light grey) overlayed onto mean AlphaMissense pathogenicity score predictions (dark grey). b, Exon 2 variant effects were mapped onto the Alphafold2 structural model of TAFAZZIN, with the structural elements encoded in exon 2 labeled. Inset shows the position of the catalytic site residues along with the measured variant effect LFC values (color scale as in a).

Strongly depleting variants were concentrated toward the C-terminal portion of the exon, with the most constrained region encompassing the conserved HX_4_D catalytic motif (**Figure 2A**). Mapping average LFC scores onto the predicted TAFAZZIN structure similarly revealed clustering of strongly depleting substitutions within and adjacent to the catalytic region (**Figure 2B**). Despite this overall constraint, individual residues within the catalytic region displayed distinct substitution profiles. Most residues surrounding H69 and D74 were highly sensitive to sequence perturbation, whereas Q70 tolerated several substitutions despite its location within the same structural loop (**Figure 2B**). At Q70, strong fitness defects were associated with select substitutions including proline and tryptophan, indicating that mutational sensitivity at this position strongly depends on the physicochemical nature of the residue. Together, these data define a landscape of sequence constraint across exon 2 and identify positions at which specific amino acid substitutions produce markedly different proliferation outcomes.

### TAFAZZIN^ex2^ variant-associated effects largely validate in monoclonal fitness assays

To test whether pooled SPE scores reflected growth phenotypes outside the competitive screening context, we isolated individual exon 2 variants by single-cell cloning and measured proliferation rates following expansion (**Figure 3A, Supplemental Table 7**). Twenty-seven recovered variants spanned the exon 2 sequence and included those with strongly depleting, intermediate and near-neutral pooled fitness scores (**Figure 3B**).

**Figure 3:**
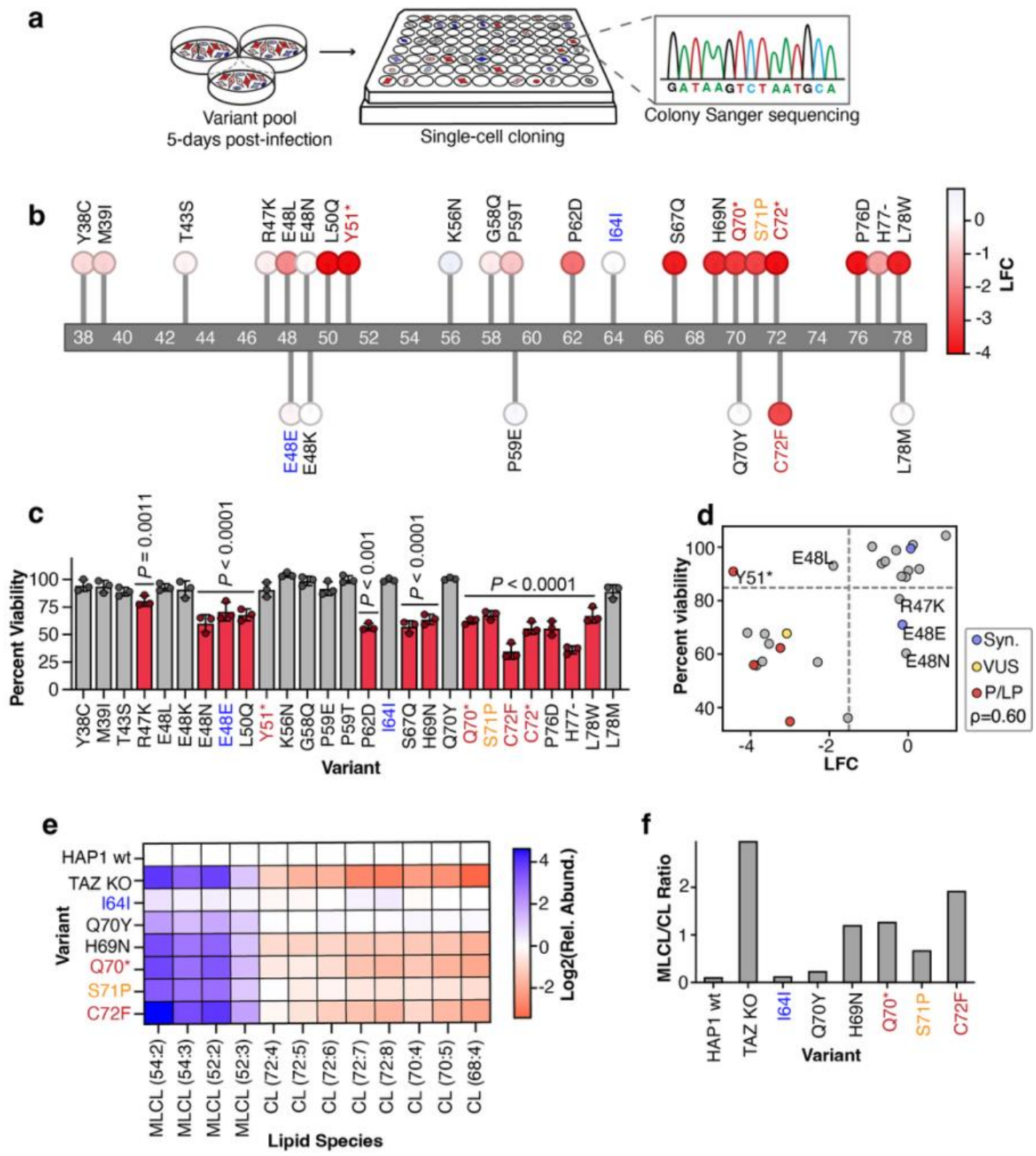
Validation of TAFAZZIN exon 2 variant effects following isolation of mutant TAFAZZIN clones. a, Flowchart of validation pipeline for individual variants. Cells were transduced with the exon2 pegRNA library, single-cell cloned and sequenced to recover individual variants, and quantified after 5 days of culture in 12-well plates. b, Summary of clonally validated variants. Color scale indicates change in growth relative to cells with wild-type TAFAZZIN, while the color of variant names indicates the variant class from the primary screen (synonymous - blue; P/LP - red; VUS - orange; uncharacterized - black). c, Growth of cells harbouring indicated variant relative to cells with wild-type TAFAZZIN. *P* value determined by one-way ANOVA followed by Dunnett’s post-hoc multiple comparisons test, comparing a given variant to the I64I synonymous viability. d, Observed change in fitness in the primary screen (LFC, x-axis) versus relative growth compared to wild-type cells (y-axis) for validated TAFAZZIN variants. Vertical dashed line indicates threshold that maximizes Youden’s J, calculated from the separation of known pathogenic and benign variants in exon 2. Horizontal dashed line indicates the statistical significance threshold obtained by one way ANOVA followed by Dunnett’s post-hoc multiple comparisons test, in which each variant was compared against the I64I synonymous control (FDR < 0.05, n = 3 biological replicates). The line is placed at the midpoint between the highest viability among variants with significantly reduced viability (80.58%) and the lowest viability among variants not significantly different from I64I (89.06%).

Individual variants produced a broad range of proliferative phenotypes. Most variants associated with negative pooled LFC values showed reduced rates of proliferation, whereas variants with near-neutral scores mostly showed wild-type-like proliferation rates (**Figure 3C**). Across the full validation set, 81.4% (22/27) of variants exhibited concordant fitness phenotypes between the primary screen and validation test with isolated clones (Spearman’s r = 0.60, **Figure 3D**). These results confirm that pooled SPE screens are able to accurately quantify variant-associated cellular fitness.

An elevated MLCL/CL ratio is a key diagnostic finding for BTHS, and is characteristic of TAFAZZIN dysfunction. To assess the relationship between cellular lipid composition and measured fitness, we performed lipidomics on wild-type HAP1 cells, *TAFAZZIN*-deficient HAP1 cells, and six clonal variants from our validation set (I64I, Q70Y, H69N, Q70*, S71P, and C72F). These were chosen to encompass a range of fitness defects from our primary screen, including disruption of the catalytic H69 residue (H69N), and further investigation of differential effects of variants at position 70 (Q70* and Q70Y). Within this set, both Q70* and C72F have been reported as pathogenic (ClinVar), while S71P is currently characterized as VUS (ClinVar) **(Supplemental Table 1).**

In all but the I64I synonymous variant, CL levels decreased relative to the wild-type background, while the MLCL level increased (**Figures 3E,3F**). Although the most pronounced increase in MLCL/CL ratio was observed in *TAFAZZIN*-knockout HAP1 cells, all five missense and nonsense variants exhibited reduced relative CL levels and increased MLCL, consistent with a range of hypomorphic effects on TAFAZZIN function (**Figure 3E,3F**). Further, the observed changes in MLCL/CL ratio reflect the change in fitness observed in the primary screen, with Q70Y having the most modest decrease in fitness and increase in MLCL/CL ratio, while H69N, Q70*, S71P and C72F show more deleterious changes (**Figure 3C-3F**). Together, these findings support that the altered cellular fitness driven by specific mutations in the *TAFAZZIN* gene are the result of a reduction in the maturation of CL by TAFAZZIN.

### Chemical genetics highlights TAFAZZIN variants that can be suppressed by ABD646

We previously identified *ABHD18* as a genetic suppressor of *TAFAZZIN* loss^28^. Inhibition of ABHD18 with the small molecule ABD646 rescues *TAFAZZIN*-deficient phenotypes in human HAP1 cell models, patient-derived fibroblasts, as well as zebrafish and mouse models ^28^. We next leveraged our SPE platform to quantify variant-specific fitness responses to ABD646 treatment at single-variant resolution. Parallel edited populations were treated with either ABD646 or vehicle control (DMSO), and treatment-associated changes in variant fitness were quantified as the difference between ABD646-treated and control LFC values (ΔLFC, **Supplemental Table 8**).

Variants that were significantly depleted in the untreated screen (FDR < 0.05) showed significantly greater positive ΔLFC under ABD646 treatment than variants with neutral baseline fitness (*p* = 1.2e-202, Student’s t test, **Figure 4A**). Positive treatment-associated shifts were concentrated across residues 46-52 and 67-79, overlapping sites of high mutational sensitivity in the untreated screen (**Figures 2A** and **4B**), linking baseline mutational sensitivity with chemical modulation of variant phenotypes. Consistent with this relationship, both annotated pathogenic/likely pathogenic and VUS variants showed significantly larger positive ABD646-associated shifts than benign/likely benign variants, although VUS exhibited greater heterogeneity in their responses (P/LP *p* = 2.8e-5, VUS *p* = 1.7e-2; one-way ANOVA followed by Dunnett’s multiple comparisons test, **Figure 4C**). Together these data show that chemical inhibition of ABHD18 can selectively reshape the *TAFAZZIN* variant-fitness landscape, adding another facet to saturation variant-effect mapping.

**Figure 4:**
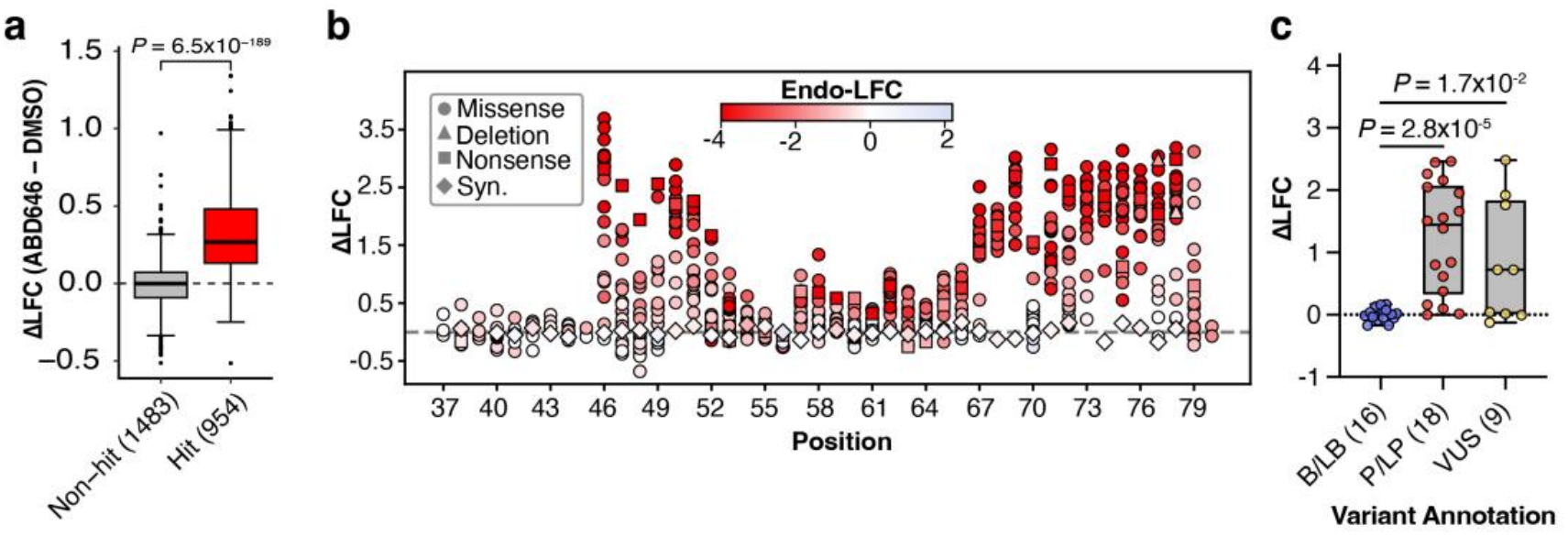
Suppression of TAFAZZIN variant effects through small molecule inhibition of ABHD18. a, Prime edited HAP1 cells were treated with the ABHD18 inhibitor ABD646 or vehicle control (DMSO). Boxplots summarize the drug-induced change in fitness scores for pegRNAs encoding deleterious variants from the primary screen (“Hit”; FDR ≤ 0.1) or “Non-Hit” (FDR > 0.1). A positive shift in LFC values between the ABD646-treated arm and the DMSO-treated arm indicates rescue with ABD646 treatment. Statistical significance was assessed using an unpaired Student’s t test. b, ABD646 rescue (positive ΔLFC) by variant class across all exon 2 amino acids shows the largest impact for deleterious variants (missense and nonsense), particularly around the catalytic resides 69-74, while synonymous variants remain largely unchanged. c, Fitness for variants annotated as B/LB is unchanged with ABD646 treatment, while P/LP and VUS are generally rescued by drug treatment.

### Gene-wide saturation prime editing reveals distinct sequence constraints across TAFAZZIN

Having established pooled SPE for exon 2 of *TAFAZZIN*, we extended the approach across the remaining ten coding exons to generate a gene-wide variant effect catalogue. The combined libraries comprise 16,274 epegRNAs (**EDF 4A**, **Supplemental Table 2**), with an average of 31 constructs targeting each amino acid position (**EDF 4B**). The proportion of edited reads varied substantially between exons, ranging from 0.96% to 19.3% at baseline, and from 1.7% to 30.3% at endpoint (**EDF 4C**). Results for exons 3 and 9, which had the lowest endpoint editing (1.7% and 2.9% respectively), were interpreted with caution. We assessed the factors that affect editing efficiency using Spearman correlation (**EDF 4D**). The percent GC (GC%) in both the PBS and RTT are positively correlated with edit installation, although editing is optimal with GC% between 40 – 60% and declines above 75%. Editing was also negatively associated with the edit length (3bp deletions were installed least efficiently), but positively associated with mutation of the PAM sequence (**EDF 4E**) and having a wild-type base in the first position of the sgRNA sequence as opposed to a mismatched ‘G’ base (**EDF 4F**). This latter point is important to note as many designers include a ‘G’ as the first base to improve expression from a U6 promoter, regardless of whether the G is properly paired. Notably, extreme GC% in any third of the RTT sequence (positions 1-7, 11-17, or 19-25) was negatively associated with variant installation. Across all exons, installation of variants encoded by multiple pegRNAs increased with the number of redundant pegRNAs, validating our inclusion of redundant constructs and using endogenous sequencing as a readout. Overall, variant recovery was similarly mutation-class dependent, with 75.7% representation of synonymous variants, 68.2% representation of missense, and 65.4% of nonsense edits (**EDF 4G**). Due to stringent filtering and differences in editing efficiency across exons, 72.9% of edits were represented at the earliest timepoint, corresponding to 61% saturation of the full TAFAZZIN coding sequence (**Supplemental Tables 3 and 4**).

Despite the variation in edit installation, gene-wide variant classes recapitulated expected fitness patterns. Synonymous and intronic variant LFCs centered close to neutral, whereas canonical splice-site, codon-deletion and nonsense variants were depleted (**Figure 5A**). Nonsense variants showed particularly strong depletion relative to synonymous variants, with an AUROC of 0.874 (*p* = 2.3e-37, two-sided Mann-Whitney U test, **Figure 5B, 5C**). Gene-wide fitness scores remained moderately correlated with computational variant effect predictors (r between 0.45-0.54, **Figure 5D, Supplemental Table 6**). These correlations were weaker than those observed within exon 2 alone, consistent with greater heterogeneity in sequence constraint across the full protein, and reduced resolution in exons with lower editing efficiency.

**Figure 5:**
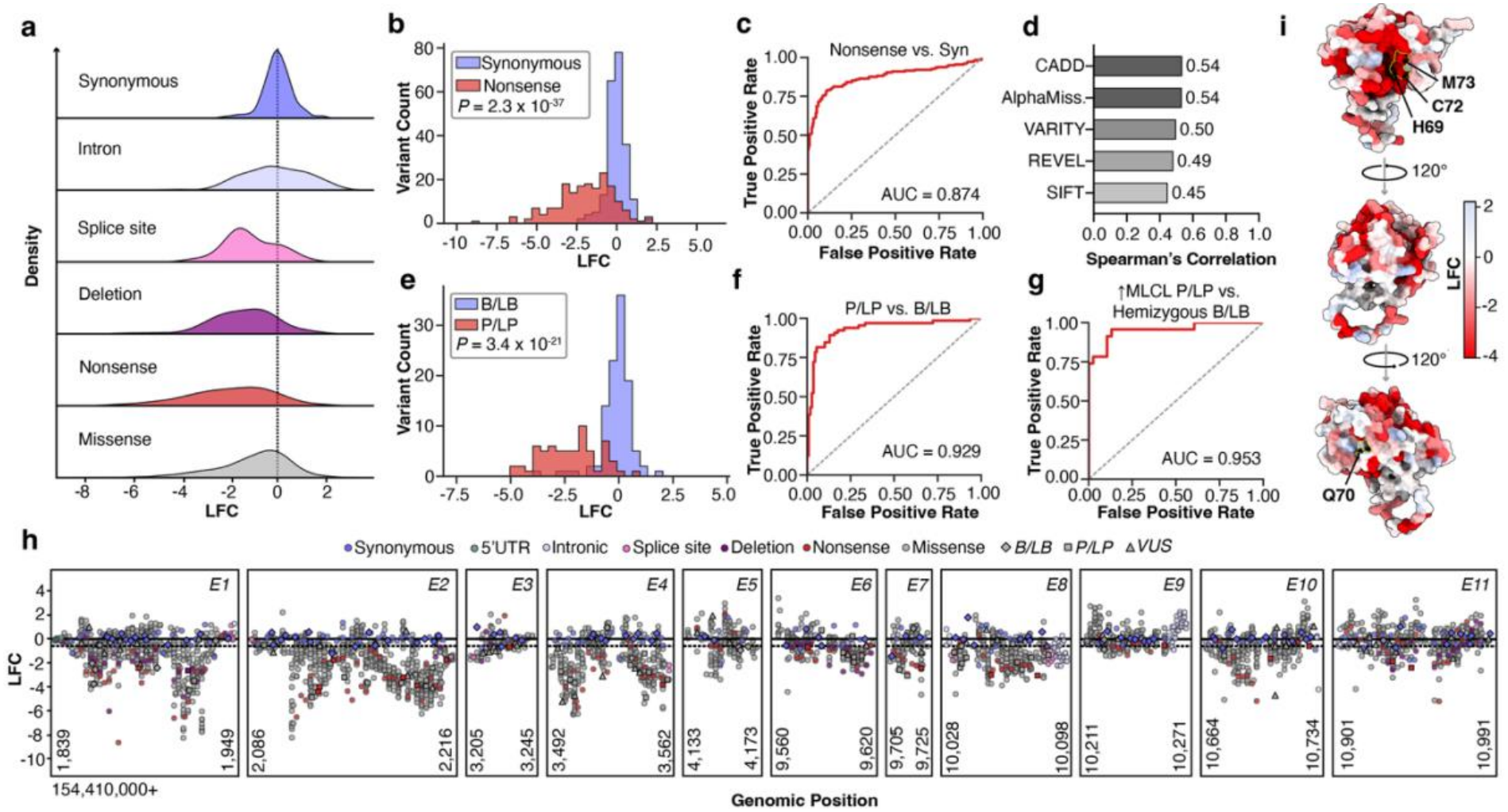
a, Distribution of LFC derived from endogenous variant abundance across different mutation types shows depletion of expected loss of function variants, while synonymous and intronic variants remain neutral. b, Depletion of nonsense variants compared to synonymous controls. Statistical significance was assessed using an unpaired Student’s t test. c, Receiver Operating Characteristic (ROC) curve showing the ability of LFC to distinguish nonsense variants from synonymous variants. Area under the curve (AUC) shown at the bottom-right of the plot. d, Correlation between LFC and the five best-performing variant effect predictors as assessed by exon 2 correlations. Spearman correlation is indicated to the right of each bar. e, Depletion of P/LP variants compared to B/LB variants. Statistical significance was assessed using an unpaired Student’s t test. f, Receiver Operating Characteristic (ROC) curve showing the ability of LFC to distinguish between all P/LP variants and B/LB variants. Area under the curve (AUC) shown at the bottom-right of the plot. g, Receiver Operating Characteristic (ROC) curve showing the ability of LFC to distinguish between P/LP variants with reported increased MLCL/CL ratios from B/LB variants found only in hemizygous males. Area under the curve (AUC) shown at the bottom-right of the plot. h, Fitness effects per genomic position and variant type spanning all TAZ exons. Synonymous variants shown in blue, intronic variants in lilac, splice-site variants in pink, deletion variants in purple, nonsense variants in red, missense variants in grey. B/LB variants shown as diamonds, P/LP variants shown as squares, VUS shown as triangles, unreported variants shown as circles. i, Alphafold2-predicted structure of TAFAZZIN, rotated by 120 degrees in each panel. Arrows point to the residues forming the HX_4_D catalytic motif.

Known variant annotations provided an independent benchmark for the gene-wide SPE. Pathogenic and likely pathogenic variants show significant depletion when compared to benign variants (*p* = 3.4e-21, two-sided Mann-Whitney U test, **Figure 5E**), with an AUROC of 0.929 (**Figure 5F, EDF 5A,5B**). At the LFC threshold maximizing Youden’s J (−0.568), binary classification achieved 89.2% sensitivity and 87.0% specificity. Restricting the comparison to pathogenic variants associated with elevated MLCL/CL ratios and benign variants observed only in hemizygous individuals increased discrimination to an AUROC of 0.953 (sensitivity = 0.957, specificity = 0.868 at an LFC threshold of −0.554, **Figure 5G**). These results support the biological relevance of fitness effects caused by perturbation of *TAFAZZIN* in HAP1 cells while showing meaningful discrimination between annotated variants, particularly within more stringently defined cohorts.

The complete *TAFAZZIN* variant landscape revealed that sequence constraint is highly non-uniform across the gene (**Figures 5H, 5I, Supplemental Table 3**). The HX_4_D motif and surrounding catalytic pocket remained the dominant regions of mutational sensitivity, while additional constrained regions were distributed throughout the protein (**Figure 5I, EDF 5**). Several features are particularly notable. For example, the transmembrane (TM) helix in exon 1 showed pronounced mutational sensitivity, particularly across positions 25-31. The exon 7-8 mitochondrial-targeting sequence (MTS) showed broad sensitivity spanning positions 185-220, whereas a discrete region within the alternatively spliced exon 5 showed localized sensitivity (**Figure 5H, EDF 2,5C**). HAP1 RNA-seq confirms the expression of both exon-5-included and exon-5-excluded *TAFAZZIN* transcripts (**EDF 2**), providing a potential context for these exon-specific effects. Finally, variants near the extreme C-terminus (positions 285-292), including several truncating and nonsense changes, showed weaker depletion than the equivalent mutation classes earlier in the coding sequence (**EDF 5**). These observations identify candidate sequence elements associated with distinct cellular fitness effects, pointing to specific regions where altered protein function, localization, or transcript regulation may contribute to *TAFAZZIN*-associated phenotypes.

We also compared our data to an independent study that generated a variant effect map for *TAFAZZIN* in HAP1 cells using homology-directed repair (HDR) (Yakob, R. *et al*, *submitted*). Sharing and comparing our SPE dataset with this orthogonal HDR-based dataset (i.e. normalized LFCs) indicated moderate global concordance (Spearman r = 0.53, **EDF 4I**) across 2,156 overlapping variants, consistent with the ability of both approaches to capture broadly similar functional signals despite substantial methodological differences.

### Probabilistic modeling for quantitative assignment of PS3/BS3 evidence strength under the ACMG/AMP framework

Having established a sequence-to-function map of *TAFAZZIN*, we next sought to relate SPE scores to interpretable measures of functional evidence. We therefore applied the American College of Medical Genetics and Genomics/Association for Molecular Pathology (ACMG/AMP) framework for variant interpretation ^2^. Under these guidelines, large-scale experimental assays such as those presented here can provide PS3 (pathogenic) or BS3 (benign) evidence for variant interpretation ^2,4^. Through Bayesian reasoning, these can be quantitatively integrated with twenty-five other criteria (i.e. population frequency, computational predictions, inheritance patterns, etc.), to support robust, well-informed variant classifications^3,15,16,27^. We focus on deriving and calibrating PS3/BS3 evidence from our functional scores, including PS3 strong (P_strong_), PS3 moderate (P_moderate_), PS3 supporting (P_supporting_), BS3 strong (B_strong_), BS3 moderate (B_moderate_), and BS3 supporting (B_supporting_). This interpretation is deliberately limited to functional evidence, as we acknowledge that cellular fitness is a context-specific phenotype that may fail to capture the full complexity of BTHS pathogenesis. Rather than serving as a standalone basis for variant classification, we provide a calibrated functional resource that can be readily integrated with orthogonal evidence to support future variant classification.

We used a two-component Gaussian Mixture Model (GMM) to calculate the probability of pathogenicity (P_2_) of each variant (**EDF 6A**). The model was trained on 60 high-confidence pathogenic and benign variants (see Methods). Five-fold cross validation of the training set demonstrated good calibration (ECE = 0.049, **EDF 6B**), indicating close agreement between predicted probabilities and observed LFC distributions. Calibration was similarly maintained when the model was applied to 112 held-out variants (ECE = 0.062, **EDF 6C**), indicating that predicted probabilities remained consistent with observed outcomes beyond the training set.

P_2_ was used to calculate Odds of Pathogenicity (OddsPath), which was then mapped onto PS3/BS3 evidence strength categories based on previously established thresholds ^3,27^. We compared resulting classifications across three alternative prior probabilities (P_1_ = 0.1, P_1_ = 0.38, and P_1_ = 0.69). These correspond to a literature-based prior established in other genes ^14,16^, a gene-specific prior derived from all reported *TAFAZZIN* single nucleotide variants, and an AlphaMissense-informed prior (see Methods), respectively^15^ (**Supplemental Table 9**). The literature-based (P_1_ = 0.1), and AlphaMissense-derived priors (P_1_ = 0.69) produced skewed distributions of PS3/BS3 strengths toward the pathogenic strong or benign strong classifications, respectively (**EDF 7A,7B**). In contrast, the gene-specific prior (P_1_ = 0.38) achieved more balanced distribution of pathogenic and benign evidence strengths (**Figure 6A**), with the variants that remain as VUS concentrated within the overlapping region of the underlying pathogenic and benign LFC distributions (**Figure 6B**). These observations support the gene-specific prior (P_1_ = 0.38) as the most appropriate of the three for systematic conversion of functional scores into PS3/BS3 evidence strengths in *TAFAZZIN*.

**Figure 6:**
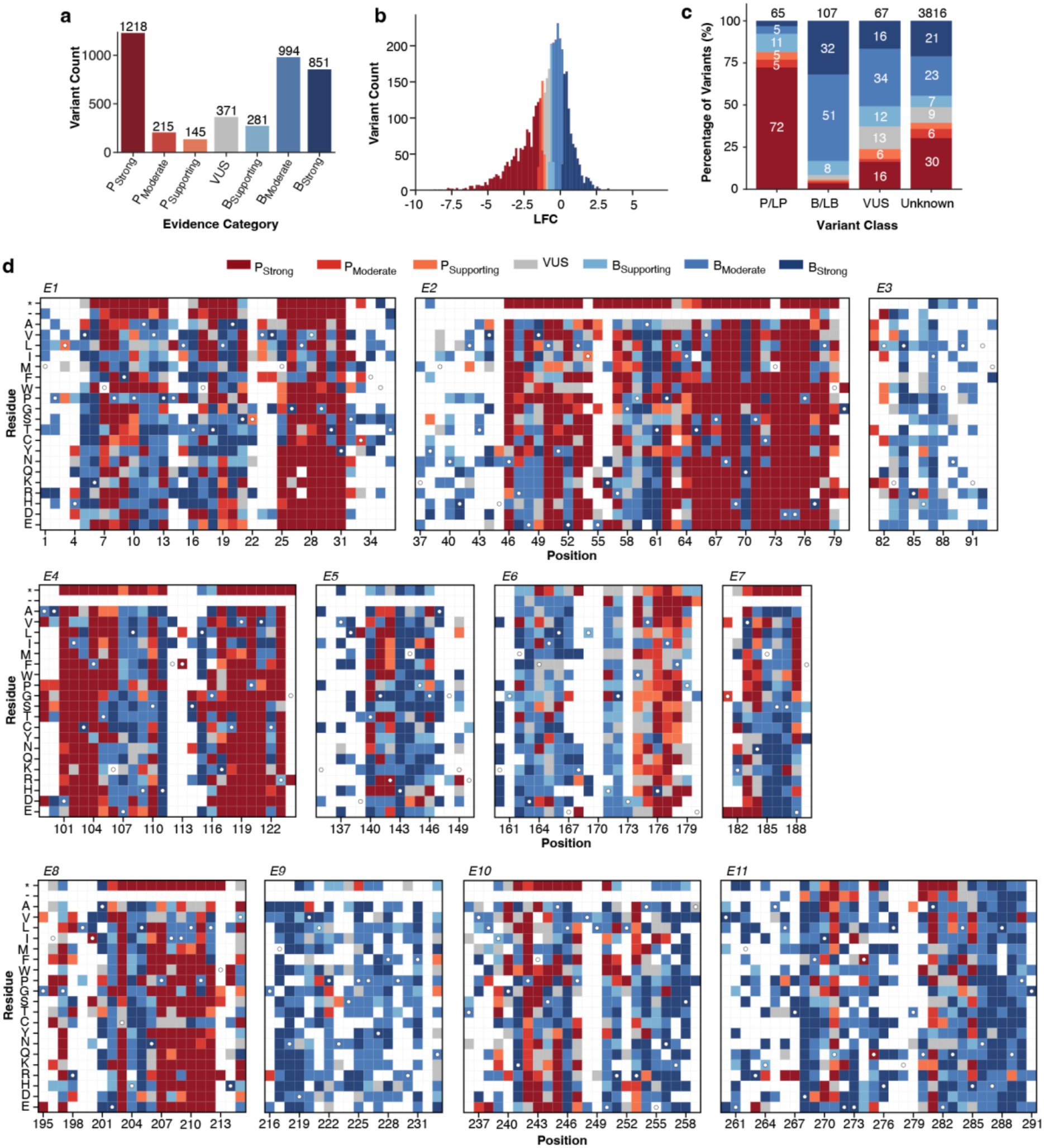
Modeling variant effects for clinical decision making. a, Number of variants in PS3/BS3 evidence strength categories, including PS3_strong_ (P_strong_), PS3_moderate_ (P_moderate_), PS3_supporting_ (P_supporting_), BS3_strong_ (B_strong_), BS3_moderate_ (B_moderate_) and BS3_supporting_ (B_supporting_). b, Distribution of variant LFC colour-coded by PS3/BS3 evidence strength category. c, Proportion of variants in each PS3/BS3 evidence strength categories per variant class, including P/LP, B/LB, VUS, and previously uncharacterized variants (Unknown). d, Variant effect map coloured by PS3/BS3 evidence strength category across modeled edits in TAZ coding sequence. Nonsense variants are shown as stars (*), and deletions are shown as dashes (−). Synonymous changes are displayed with a white dot.

Across 4,055 variants modelled, 3,684 (91%) were assigned PS3/BS3 evidence strength categories (**Figure 6A**). Known pathogenic or likely pathogenic variants were predominantly assigned pathogenic evidence, with 53/65 (82%) assigned to PS3 supporting, moderate, or strong evidence. Similarly, 97/107 (91%) known benign or likely benign variants were correctly assigned to BS3 categories (**Figure 6C**). Misclassification rates of benign/likely benign (6/107, 6%) and pathogenic/likely pathogenic (12/65, 18%) variants were consistent with the previously characterized separation of SPE-derived fitness scores (**Figure 5E, 6C**).

Overall, we provide evidence for 58/93 (63%) reported VUS, in addition to 3,816 previously unreported variants (**Figure 6C**). VUS showed heterogenous functional effects, with 15/67 (23%) assigned to pathogenic and 42/67 (62%) benign evidence categories. Among previously unreported variants, 1,526 (40%) were assigned to pathogenic and 1,946 (51%) were assigned benign evidence categories (**Figure 6C**). The complete set of PS3/BS3 evidence strengths quantified across the *TAFAZZIN* coding sequence is summarized in **Figure 6D** and **Supplemental Table 9**. Together, these data provide calibrated functional evidence for the majority of reported VUS and establish a broad functional landscape spanning thousands of previously uncharacterized TAFAZZIN variants.

## DISCUSSION

Despite the monogenic basis of BTHS and the prospective utility of sequencing in disease diagnosis, clinical interpretation of *TAFAZZIN* variants remains challenging, with nearly a third of reported variants classified as VUS, and thousands of unreported variants. Here, we utilize pooled saturation prime editing (SPE) for high-throughput screening of cell fitness, generating a gene-wide sequence-to-function variant effect map of *TAFAZZIN*. Across 4,055 variants, we assign functional scores to 63% of previously reported VUS, in addition to 3,816 previously uncharacterized variants.

SPE measures sequence abundance of two different loci: the endogenous locus where edits were installed, and the integrated epegRNA cassette encoding such edits. EpegRNA abundance produced substantially weaker functional signal compared to endogenous sequence-based readouts. This is likely because epegRNA pools contain a considerable fraction of non-functional constructs, leading to incompletely edited alleles that dilute selection-based effects ^19,44^. Further, endogenous sequence allows for filtering of only successfully edited samples, increasing signal-to-noise ratios, and allowing clear separation between pathogenic and benign variants. Even so, pegRNA-only approaches offer clear advantages in scalability and experimental throughput, as they eliminate the need for individual endogenous locus amplification and deep sequencing. We expect that continued optimization of prime editing efficiency and pegRNA design, together with the incorporation of sensor-based filtering ^19,44,45^, will make pegRNA abundance an increasingly viable standalone readout of variant effects, enabling comparably powered screens at substantially greater scale.

The resulting mutational landscape identifies pronounced regional substitution-specific differences in cellular fitness, with the strongest mutational constraints concentrated around the conserved catalytic region. Saturation of exon 2 revealed mutational intolerance in the HX_4_D motif, while identifying positions with distinct constraints on residue identity, even within the catalytic site. For example, substitutions at Q70 are mostly tolerated except for select physicochemical changes. Another example is the exon 1 transmembrane helix, where different regions show diverging patterns of mutational sensitivity, with the strongest effects concentrated across positions 25-31. Moreover, a discrete region within an alternatively spliced exon (residues 140-141, **EDF 5**) showed localized sensitivity, while the extreme C-terminus of the protein was tolerant to substitution (residues 285-292 **EDF 5**). These observations suggest that *TAFAZZIN* mutational constraint reflects more than conservation or structural annotation, instead pointing to the underlying molecular mechanisms of *TAFAZZIN* dysfunction. While SPE-derived scores do not themselves establish such mechanisms, they provide experimentally defined targets for future structural and biochemical investigation.

The quantitative resolution of the SPE landscape can also be used to interrogate genetic pathway relationships at single-variant resolution. Pharmacological inhibition of ABHD18 in combination with some of the 727 amino acid variants in exon 2 preferentially shifted subsets of variants with strong baseline fitness defects. These effects were spatially structured across exon 2. This suggests that chemical-genetic perturbation can reveal an additional layer of information beyond baseline variant fitness, offering preliminary insight into the genotype-associated therapeutic responsiveness necessary to inform personalized therapeutic approaches. Extending this analysis across the complete *TAFAZZIN* coding sequence could help determine whether modification of growth through chemical perturbation is associated with mutation severity, residual *TAFAZZIN* activity or specific structural regions.

While ultimately displaying greater sensitivity and specificity, raw endogenous sequence abundance reflects both edit installation kinetics and variant-specific effects on cellular proliferation. Disentangling the two presents a key challenge for accurate quantification of variant fitness. To address this, we utilized adjacent synonymous controls designed to capture the local editing behavior while minimally perturbing protein function, allowing us to estimate the effects of editing kinetics on abundance scores. Since synonymous variants can themselves display functional consequences, we further mitigated positional biases through a sliding window normalization across neighbouring edits. Although this substantially improved score calibration, residual edit-dependent effects likely remain. Indeed, we observe a subset of variants expected to be functionally neutral that display modest enrichment, suggesting that factors beyond positional context, including pegRNA-specific design characteristics and edit type, contribute to variability in measured variant effects. Expanding the diversity of matched control edits will further enhance normalization accuracy and reduce score variance in future SPE studies.

Consistent with these technical limitations, we observe incomplete separation between pathogenic and benign score distributions, likely reflecting residual experimental noise arising from heterogeneous edit installation efficiencies across variants. Notably, our framework demonstrates stronger performance in the identification of benign variants relative to pathogenic variants. This asymmetry may reflect limitations inherent to cellular fitness assays, which cannot fully capture organismal-level or tissue-specific consequences of *TAFAZZIN* dysfunction. Additional phenotypic readouts beyond proliferation, such as lipidomic quantification of MLCL/CL ratios with individual variants, may further improve sensitivity to pathogenic effects.

Beyond functional observations, SPE scores provide a resource for *TAFAZZIN* variant interpretation. Variant fitness correlated with multiple variant-effect predictors and distinguished reported pathogenic and benign variants. Discrimination was strongest when considering alleles with independent biochemical and genetic inheritance context, including pathogenic variants with documented increases in MLCL/CL ratios and benign variants observed in hemizygous individuals, implying our experimental scores capture components of *TAFAZZIN* dysfunction relevant to BTHS. To bridge quantitative functional measurement with potential application, we translated functional readouts into interpretable evidence categories under the ACMG/AMP framework for clinical classification ^27^. Our work addresses the two evidence types pertaining to functional studies, PS3 and BS3. Full variant classification requires aggregation of all additional evidence on a per-variant basis, with each layer contributing an evidence-strength-dependent weight ^3,4,27^. Accordingly, our scores have been calibrated to enable modular integration into established clinical interpretation workflows, facilitating the incorporation of quantitative functional measurements into *TAFAZZIN* variant classification.

This study represents one of the first applications of pooled saturation CRISPR-prime editing to systematically assess variant function in a dropout screen^19-21,46^. Consequently, interrogating variant effects across the ∼2,000 essential genes in HAP1 cells by assaying fitness is possible^25,47^. Extending this approach towards a wider range of phenotypic assays is conducive to ultimately scaling toward genome-wide functional classification of VUS. Collectively, our work demonstrates that CRISPR-prime editing can be leveraged to both characterize human genetic variation at scale and generate variant-specific profiles for essential genes. The resulting mutational landscape advances our understanding of genetic variation in the context of rare disease and provides a resource for more accurate diagnosis and treatment of BTHS.

The HDR study generated a larger total number of edited coding variants (5,672 versus 4,392), while the pooled SPE approach reported more unique amino acid substitutions (3,926 versus 3,353). These observations suggest that there are distinct advantages of each platform. HDR produces highly robust and consistent measurements for variants that can be efficiently generated, but achieving comprehensive variant representation across a gene is constrained by editing biases inherent to donor-mediated repair. In contrast, SPE is readily adaptable to the systematic installation of diverse sequence changes at targetable loci, facilitating broader amino acid-level coverage. However, SPE is itself limited by sgRNA target site availability and variable pegRNA performance, which can leave portions of the target gene inaccessible. Together, these findings highlight the complementary nature of HDR and SPE, and suggest that each offers unique advantages for functional variant assessment.

## ACKNOWLEDGEMENTS

We thank members of the Moffat lab, Rui Zhu (Yale University) and Vinicius Cauẽ Furlan (TCAG and Program in Genetics & Genome Biology, SickKids) for helpful discussions. C.S.C. is partially funded by a CIHR Doctoral Award. S.M. was funded by a Barth Foundation Training Award. Funding sources include: CIHR (PJT-463531 and PJT-584283 to JM, PJT-462511 to EAI) and a Barth Foundation Research Grant (to JM). J.M. is the GlaxoSmithKline Chair in Genetics and Genome Biology at the Hospital for Sick Children and University of Toronto.

## AUTHOR CONTRIBUTIONS

Conceptualization and design of the study: SNM, KRB, PM, CSC, EAI, JM

Experimental investigation: CSC, PM, DKK, NG, OS, KA, RB, AGF, AI, SM, GCS

Data analysis: CSC, KRB, AI, EC, FZ, GSC

Writing and editing: CSC, KRB, PM, SNM, AGF, JM

Supervision: JM, EAI, SWS

Funding acquisition: JM, EAI

## DECLARARTION OF INTERESTS

E.A.I. is a co-founder of and holds equity in VUS Genetics, a company developing approaches to the interpretation of variants of uncertain significance. The remaining authors declare no competing interests.

## DECLARATION OF GENERATIVE AI AND AI-ASSISTED TECHNOLOGIES IN THE WRITING PROCESS

During the preparation of this manuscript, we used AI-assisted tools to improve grammar and language clarity. Following their use, the content was carefully reviewed and edited by the authors, who take full responsibility.

## DATA/CODE AVAILABILITY STATEMENT?

All novel code is available on GitHub upon publication.

## METHODS

### Plasmids

pSBtet::PEmax, doxycycline inducible PEmax, was generated by PCR-based sub-cloning. Briefly, PEmax was amplified from pCMV-PEmax (Addgene, #174820) by using forward primer, 5’ TTCCTACCCTCGAAAGGCCTCTGAGGCCACCATGAAACGGACAGCCGACGGA 3’ and reverse primer, 5’ TATCGATGGAAGCTTGGCCTGACAGGCCTTAGTCCAGCTTCACTCTCTTAGCGG 3’. Then, the fragment was ligated into pSBtet-RB (Addgene, #60506) by T4 (NEB, M0202) via two SfiI sites.

### Doxycycline-inducible PEmax cell line

HAP1 cells harboring a 13bp deletion in MutL homolog 1 (MLH1) were obtained from Horizon Discovery (HZGHC000343c022) and engineered in-house to express the PEmax prime editor through Sleeping Beauty transposition. As HAP1 cells are known to undergo spontaneous diploidization, the cells were first haploidized at the TAFAZZIN locus using CRISPR sgRNAs targeting the 5’ and 3’ UTRs. Cells were maintained in Iscove’s Modified Dulbecco’s Medium (Wisent Bioproducts, 319-106-CL), 10% fetal bovine serum (Wisent Bioproducts, 098450), and 1% penicillin/streptomycin (Wisent Bioproducts, 450-201-EL).

To generate the PEmax-expressing HAP1 MLH1 KO cell line, 9×10^4^ MLH1 KO cells were seeded per well of a 12-well plate. The next day, cells were transfected with 0.1 µg of pSBtet::PEmax and 0.2 µg of SB100X (Addgene, #127909) using FuGENE HD transfection reagent kit (Promega, E2311) following the manufacturer’s instructions. One day after the transfection, cells were selected with Blasticidin S (Thermo Fisher Scientific, A1113903) at 10 µg/mL for ten days. TdTomato-positive cells were sorted into 96-well plates using a Sony MA900 Cell Sorter, along with their fluorescence indices. The highest red-positive clonal cells (#C5, FI, 331,319) were maintained and used in the present study. PEmax expression was validated by Western blot (see below).

### Validation of PEmax expression

#C5 clonal cells were seeded in a 12-well plate (7×10^4^ per well). The next day, cells were treated with vehicle or doxycycline at a concentration of 1, 10, 100, and 1000 ng/mL. After 24 hours, cells were harvested by trypsin-EDTA (Wisent Bioproducts, 325-043-EL), and lysed with RIPA buffer (50 mM Tris-HCl at pH7.4, 150 mM NaCl, 1 mM EDTA, 1% sodium deoxycholate, 1% NP-40, 1% Triton X-100) containing protease inhibitors (Thermo Fisher Scientific, 78440). 20 µg of total protein was loaded per well of a NuPAGE 3%-8% Tris-acetate protein gel (Thermo Fisher Scientific, EA03785BOX), and separated by gel electrophoresis. Protein was transferred to an iBlot 2 NC Mini Stacks (Thermo Fisher Scientific, IB23002) using iBlot 2 Dry Blotting System (Thermo Fisher Scientific, IB21001). The membrane was blocked with TBS-T (100 mM Tris-HCl, 150 mM NaCl, 0.1% Tween-20, pH7.5) containing 5% skim milk for one hour at room temperature. Then, the membrane was incubated with mouse anti-Cas9 antibody (Abcam, ab191468, 1:1,000) or rabbit anti-GAPDH antibody (Cell Signaling Technology, #2118, 1:1,000) at 4°C overnight. The membrane was washed three times for 30 min with TBS-T and incubated with goat anti-mouse IgG (abcam, ab205719, 1:10,000) or goat anti-rabbit IgG (MilliporeSigma, AP307P, 1:10,000) at room temperature for one hour. The membrane was washed with TBS-T for 30 minutes, treated with SuperSignal West Pico Plus Chemiluminescent Substrate (Thermo Fisher Scientific, PI34577), and visualized by a ChemiDoc XRS+ system (Bio-Rad).

### TAFAZZIN-specific haploidization

TAFAZZIN genomic sequences were downloaded from UCSC genome browser (https://genome.ucsc.edu/). sgRNAs targeting sites flanking the TAFAZZIN gene were designed on the evolutionary non-conserved intergenic regions. Their efficiency and specificity was predicted by using CHOPCHOP tool. The highest performing sgRNAs were selected and purchased from Synthego. 1.5×10^5^ #C5 clonal cells were electroporated with a set of sgRNAs targeting the 5’ (5’-CTGGCTGCTTAATGCATAGG-3’) and 3’ (5’-CACTTATATGATGTACTTAC-3’) of the TAFAZZIN gene, according to the manufacturers’ protocol, MPK5000S (Neon Transfection System, ThermoFisher Scientific). In brief, 9×10^5^ cells were mixed with 0.5 µL of each 100 uM sgRNA and 100 pmol of Cas9 protein per well. The next day, media was replaced with fresh complete media. After two days, cells were detached and sorted into 96-well plate using SONY MA900 Cell Sorter. Sorted cells were propagated for 10 days, and the TAFAZZIN copy number was assessed by Droplet Digital PCR using the TaqMan probe, Hs01977704_cn (4400291, ThermoFisher Scientific).

### Cell culture

Cells were grown in Iscove’s modified Dulbecco’s medium (IMDM; Wisent Bioproducts 319-105) supplemented with 10% FBS (Gibco A5256701) and 1% penicillin-streptomycin (Wisent Bioproducts 450-201) at 37°C and 5% CO_2_.

### Epeg RNA library design

The genomic sequence for each coding exon plus 20 nucleotides of intronic sequence was extracted from the UCSC Genome Browser using the Gencode V43 annotation for ENST00000601016. FASTA files for each exon were loaded into Geneious Prime (v.2023.1), which was using to identify and visualize all possible Cas9 single-guide RNA sequences. Overlapping sgRNAs were manually pruned to remove lower scoring guides. The remaining guides and their genomic coordinates were exported, and the first base of each 20nt sgRNA was replaced with a G for optimal expression from the U6 promoter. Sequences for the PBS sequence were computed as the reverse complement of sgRNA positions 4-17. RTT positions were then calculated, and 28 nucleotide (to allow for codon deletions) genomic sequences were extracted from the chrX FASTA file using bedtools.

Starting at position 1 of the RTT, all possible single-nucleotide variants were designed, recording the amino acid encoded by the modified codon. Once SNV changes were made for each codon position, if the codon being mutated was completely within the current exon bounds, the remaining amino acids not included were introduced by codon-level (three nucleotide) mutations, using the highest frequency human codon for each substitution. The component sequences were then concatenated for ordering as an oligo pool as follows:

5’ - atcttgtggaaaggacgaggtaccg – sgRNA - gtttcgagacg - [9nt random stuffer] - cgtctcggtgc – RTT - PBS – cgcggttctatctagttacgcgtta - 3’

### Library cloning and production

The lentiviral vector pLCHKO (Addgene 155048) was modified to include the tevopreQ1 sequence at the 3’ end of the epeg cloning site. This vector, pLCHKO-tevopreQ1, was digested with BspM1 (New England Biolabs R0502) overnight at 37°C to release the stuffer sequence, and the linearized backbone was gel purified. Oligonucleotides of 139bp encoding the spacer, RTT and PBS sequences of each epeg and containing a 31bp stuffer sequence between the spacer and RTT in lieu of the optimized scaffold were designed and synthesized as discreet pools targeting each exon of TAFAZZIN (Twist Biosciences). Each epeg sequence also contained a sequence homologous to a region of the U6 promoter at the 5’ end (left homology arm) and the tevopreQ1 motif at the 3’ end (right homology arm) (**Supplemental Table 2**). Each pool was amplified using six cycles of PCR with primers targeting the homology arms and the pools were cloned into the linearized backbone using NEBuilder HiFi assembly (New England Biolabs E2621). The assembly reactions were precipitated with ethanol and resuspended in distilled water after drying the pellet. The DNA for each pool was electroporated into Endura electrocompetent *E. coli* (Lucigen 60242) using 0.1cm cuvettes (Bio-Rad 1652089). The electroporation reactions were diluted in LB and allowed to recover for one hour at 30°C. Following the recovery step, each reaction was diluted in LB and incubated for 18-20 hours at 30°C, and plasmid pools were recovered by maxi prep (Life Technologies K210017).

Purified library plasmid for each exon pool was digested with Esp3I (Life Technologies FD0454) overnight at 37°C to remove the epeg stuffer and the linearized plasmids were gel extracted. Zero-blunt TOPO plasmid containing the optimized epeg scaffold sequence was similarly digested with Esp3I and the scaffold was recovered by gel purification. The optimize scaffold was inserted into the digested and purified plasmid pools via T4 ligation (New England Biolabs M0202) using a 1:5 vector to insert ratio for one hour at room temperature. Ligation reactions were ethanol precipitated, transformed into Endura electrocompetent cells and maxi prepped as described above. A 10,000x dilution of each electroporation reaction was spread on LB agar plates to allow for calculation of fold coverage for each library. Each of the 11 exon-specific libraries was sequenced by Illumina next-generation sequencing to confirm epeg representation and library distribution (**EDF 2A**). Library virus for each exon was produced in 293T cells co-transfected with epeg library plasmid, psPAX2 (Addgene 12260) and pMD2G (Addgene 12259) with X-tremeGENE 9 (Roche XTG9-RO). Media was changed to viral harvest media (DMEM+BSA) after 16 hours and viral supernatant was harvested 48 hours post-media change.

### CRISPR prime screening

HAP1-PEmax cells were transduced with lentiviral epeg libraries at a multiplicity of infection (MOI) of ∼0.3 and a minimum 2000x coverage per epeg. Cells were incubated with virus for 18-20 hours and successfully transduced cells were selected using puromycin for 48 hours. Cells were collected following puromycin selection and pellets were frozen for gDNA extraction (T0). Remaining cells were split into technical triplicate arms and passaged every 3-4 days for 32 days (T32) maintaining the fold-coverage at each passage. Pellets for gDNA extraction were collected at each passage.

The exon 2 screen carried out in the presence of ABD646 (Lundbeck) was performed as described above; however, each replicate was split into parallel arms following the first passage (T4) and treated with either DMSO (control arm) or ABD646 (5µM in DMSO) every other day in fresh media.

### Sequencing

Genomic DNA was extracted from cell pellets collected at T0 and T32 for each exon library. The epeg sequences were amplified using a 2-step PCR method. Primers specific to sites within the epeg transfer plasmid were used to amplify a region of 500bp containing the U6 promoter, spacer, scaffold, RTT and PBS and 3’ vector sequence downstream of the tevoPREq1 sequence (PCR1). This amplified product was gel purified and used as template for a second round of PCR using primers specific to 3’ end of the optimized scaffold and tevoPREQ1 sequence (PCR2). The PCR2 primers additionally contained adapters and indices for Illumina sequencing (i5, i7). The resulting 74bp amplicon was sequenced using Illumina NovaSeq X 1.5B flow cell and SR75 kit with unique i5 and i7 barcode pairs for each sample. Samples were sequenced using a custom recipe of 21 dark cycles, 36 read cycles and 2 x 8 cycles for the indices. The sequencing reaction was also spiked with 15% PhiX to increase sequence diversity. Endogenous loci were amplified from the same genomic DNA using a 2-step PCR to first amplify the genomic region around each exon and then to add Illumina indices to each amplicon. Exons were sequenced using Illumina NovaSeq X PE300 cycle kit.

### pegRNA Enumeration

A FASTA file was prepared for the TAFAZZIN pegRNA library where each entry represented a combination of RTT + PBS. Redundant sequences, where the same variant was encoded by multiple pegRNAs, were merged so that the FASTA file contained only unique sequences. The FASTA file was indexed using bowtie-index. Reads per sample were obtained as .ORA files, and converted to FASTQ using orad (v2.7.0). Reads were aligned against the reference using bowtie (v1.3.0) requiring end-to-end alignments with zero mismatches (−v 0) and reporting a single match (−k 1). Alignments were written in SAM format, and a count of each pegRNA ID in the output was performed using samtools (v1.13) and a Bespoke Perl script.

### Endogenous Variant Enumeration (Exon 2)

Amplicon reads were obtained as .ORA files, and converted to FASTQ using orad (v2.7.0). Reads were prefiltered using a custom Python script to ensure only the highest fidelity reads were retained, where both reads in the pair agreed, correcting mismatches where possible. More specifically, for each read pair, a local alignment was performed in Python using the PairwiseAligner function from the BioPython project using a match score of 2, mismatch score of −1, gap score of −1, and gap extension score of −0.5. If the locally aligned read1 and read2 contained mismatched bases, an error correction step was performed as follows. For each mismatched position, the base call with the higher quality score if the score was greater than 30 was copied into the position with the lower score. After error correction, only matching read pairs with length greater than 36bp were retained.

For alignment, a FASTA file of all expected variant sequences was prepared by concatenating each RTT sequence with the surrounding genomic context, and merging any identical sequence records to produce a non-redundant reference. The FASTA file was then indexed with bowtie (v1.3.0). Paired-end alignments were then performed using bowtie, allowing zero mismatches (−v 0) and trimming a single nucleotide from the 3’ end of the reads (−3 1). The resulting SAM file was then processed to count the occurrences of each RTT-encoded variant using a bespoke Perl script.

### Endogenous Variant Enumeration (Remaining exons)

As each exon was amplified by unique primers and sequenced with a different starting distance from the intron-exon boundary, samples for each exon were processed separately. Amplicon reads were obtained as .ORA files, and converted to FASTQ using orad (v2.7.0). Reads for each exon were trimmed using a unique set of linked or unlinked adaptor sequences using cutadapt with the following parameters: -e 0.1 -q 10 –discard-untrimmed -m 36 -l <length> -L <length>. The following table lists the adaptors and length parameters for each exon (Table 1):

**Table 1:** Cutadapt parameters used for read pre-processing.

| Exon | Adaptors | -l | -L |
|---|---|---|---|
| 1 | -g TTGGCGCAGG -a GTTTGGGCGC -G GCGCCCAAAC -A CCTGCGCCAATTT |  |  |
| 3 | -a CAGGGGCATG...CGAAGTGGGC -A GCCCACTTCG...CATGCCCCTG | 85 | 85 |
| 4 | -g GCAGGACTAA -G CTCCCTGCAC | 126 | 119 |
| 5 | -g GCGCAGGCCA -G GACAAGTGTG | 130 | 130 |
| 6 | -g TACTGATAGG -a GTTTGGGCGC -G TGTTGCGCCCAAA -A CCTATCAGTA | 121 | 121 |
| 7 | -g GGGATGGGCTC -G TGGCTGTGGC | 92 | 92 |
| 8 | -g TGCTAACATT -G CCATCTCTCT | 103 | 103 |
| 9 | -g ACGTCTGGCC -G CAGCAGACAGGCA | 103 | 88 |
| 10 | -g CTCCTACTGC -G GCGCCCAAAC |  | 125 |
| 11 | -g TTGGCGCAGG -G CCCAAACCCAG | 138 | 133 |

After trimming, alignments were performed as detailed for exon 2, with a custom reference file for each exon prepared as described above.

### Blacklisting pegRNA Designs

An advantage of sequencing the endogenous loci instead of simply the pegRNA cassette or sensor sequence is that the precise editing outcomes can be explored and quantified. After an initial round of analysis, we discovered several design constraints that prevented variant installation, as well as some sgRNAs that were ineffective for prime editing. Poor performing pegRNA’s in the sub-libraries were identified using the following constraints, and a blacklist was built to remove these pegRNAs from further consideration.

- PBS GC% > 75%
- RTT (pos 1 – 7) or full RTT GC% > 0.7
- PolyT sequences (T{4,})
- BsmBI restriction site

### Data Analysis Pipeline

The following analysis was performed on each exon separately using R (version 4.4.3, R Core Team 2025), DESeq2 (version 1.46.0) and apeglm (version 1.28.0)^48^. For pegRNA sequencing, the abundance of each pegRNA construct is uniquely represented in the read count matrix. However, for sequencing of endogenous loci, the abundance of each individual variant forms the unit of measurement, even though multiple independent pegRNAs may contribute to the variant installation. For each exon, raw read counts from T0 and three independently cultured end-points (T32A, T32B and T32C) were concatenated using either the unique pegRNA ID, or a variant_id in the case of endogenous sequencing, for merging. Each variant was annotated with the variant consequence, amino acid position, edit class, and exon identity. A separate mapping table linked each endogenous variant to one or more candidate pegRNAs capable of generating the variant.

Reads were normalized and adjusted using synonymous variants as controls with DESeq2 using the median-ratio method. Normalized T0 abundance in the endogenous sequencing was used as a proxy for pegRNA performance, and variants uniquely targeted by a single sgRNA were included to assess sgRNAs. For each sgRNA, the distribution of T0 counts across variants was compared to the distribution observed for variants of similar edit classes. Robust standardized residuals were calculated using median absolute deviation (MAD)-based scaling. sgRNAs were considered underperforming if they had at least 20 uniquely attributable variants, had a median standardized T0 residual ≤ −2, and at least 70% of the associated variants with normalized T0 abundance below a threshold of 20. Further, the primary analysis was performed only on variants with a normalized T0 abundance of at least 20.

Synonymous variants were used as neutral controls for size factors when at least 15 synonymous variants were retained after filtering. When fewer than 15 synonymous variants were present, size factors were estimated from all variants within the exon. Log_2_( fold-change ) values were computed using the Wald test in DESeq2. To improve effect-size estimation for variants with low read depth, LFCs were shrunk using the adaptive shrinkage method in apeglm.

Because the primary hypothesis is that deleterious variants would deplete over time, *p* values were computed using a one-sided t test. After scoring each exon and merging the results, a global multipe hypothesis test was applied using the Benjamini-Hochberg method (PMID: 2218183). Variants were considered significant with an FDR < 0.05.

### Calculation and Normalization of Variant Log Fold Changes (LFC)

In some cases, position-specific effects were observed across exons. Under the assumption that synonymous variants are functionally neutral, these were used as internal controls to estimate position-dependent neutral baseline scores, minimizing the influence of prime editing kinetics. Variant LFCs were further normalized using a rolling-window approach, where each variant was adjusted by the mean LFC of surrounding synonymous variants

A symmetric window spanning ±2 amino acids was used (i.e. window size = 5 residues). To prevent smoothing across discontinuities in protein coverage (i.e, exon boundaries or regions lacking data), protein positions were first segmented into regions of continuous amino acid coverage (regions with at least one amino acid change detected), and normalization was performed independently within each segment. Remaining synonymous variant gaps were filled within each segment using linear interpolation across neighbouring positions. At region boundaries, missing values were assigned from the nearest available score to ensure complete positional coverage. The resulting synonymous baseline was subtracted from each variant’s LFC to obtain locally normalized scores.

Intronic variants were normalized using the nearest exonic synonymous baseline. Since only 20 base pairs flanking each exon were assayed, this corresponded to using the baseline from the first or last exonic position for upstream and downstream intronic regions, respectively.

### Clonal Validation of Cellular Fitness

HAP1-PEmax cells were transduced with the lentiviral epeg library targeting TAFAZZIN exon 2 at a multiplicity of infection (MOI) of ∼0.3 and incubated for 24 hours. Successful integrants were selected by puromycin treatment for 48 hours and cultured for an additional 72 hours. Variant pools were then diluted to a concentration of 0.5 cells/mL and plated onto 96-well plates to obtain one cell per well (100 µL cell dilution/well). Single cells were cultured for 10 days, after which colonies were expanded onto 6-well plates. Upon reaching 80-90% confluency, 1×10^6^ cells were frozen (in 90% FBS, 10% DMSO), while the remaining cells were harvested for gDNA extraction (QuantaBio). Exon 2 was PCR-amplified from each sample, PCR-purified (Monarch), and Sanger sequenced using primers listed in Table 2.

**Table 2:**
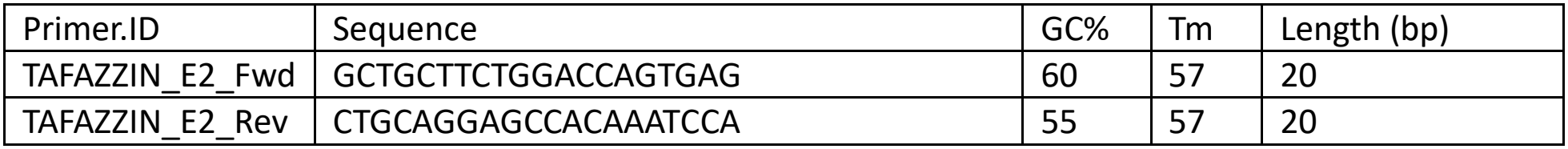
Primers for PCR-amplification and Sanger sequencing of TAFAZZIN exon 2.

Successfully edited cells were thawed and passaged once before being split into three independent populations. Cells were passaged every 3-4 days for 1.5 weeks to allow for divergence in populations. 1×10^4^ cells were then plated in triplicate in 12-well plates and grown for 120 hours, after which each well was counted (Countess, ThermoFisher). Percent viability was calculated by comparing HAP1-PEmax wild-type cell counts to those of each variant sample, where:

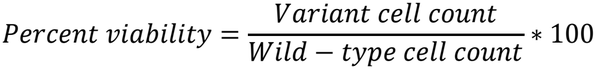

To define thresholds for comparison between pooled screening scores and clonal validation data, cutoffs were established independently for normalized LFC and percent viability. For LFC, a threshold of −1.5 was determined using Youden’s J statistic, calculated from the distribution of known pathogenic and benign variants. For viability, the cutoff was defined as the midpoint between the highest viability not significantly different from wild-type and the lowest value showing a statistically significant reduction.

### Cardiolipin and Monolysocardiolipin Quantification

5 million cells per sample were pelleted and flash-frozen for lipid species quantification. Lipids were extracted as previously described using a modified Bligh and Dyer protocol with 100 nmol 1,1′,2,2′-tetramyristoyl cardiolipin used as an internal standard (Avanti Polar Lipids, Alabaster, AL US). Normal phase high pressure liquid chromatography coupled to electrospray ionization mass spectrometry (LC-ESI-MS) was performed in the Sciex API4000 triple quadrupole ion trap (QTRAP) as previously described^49^. Standard curves were made using tetraoleoylcardiolipin (Avanti Polar Lipids, Alabaster, AL US) as a reference standard. Absolute amounts in nmol/mg of 8 cardiolipin molecular species having a mass/charge ratio (m/z) of 1400, 1426, 1428, 1448, 1450, 1452, 1454 and 1456 representing cardiolipin with total side chain carbons:double bonds of 68:4, 70:4, 70:5 and 72:8 though 4 respectively. Four MLCL species were reported: m/z 1166, 1168, 1192, and 1194 having side chains of 52:3, 52:2, 54:3 and 54:2 respectively. CLs and MLCLs were measured in nmol/mg and converted mathematically to either relative change from the HAP1 control or the ratio of the sum of monolysocardiolipin species to cardiolipin species was calculated. All species amounts were corrected for their M+2 isotopic masses.

### Statistical modeling of variant functional impact

Normalized LFCs were used as input for a Gaussian Mixture Model (GMM), implemented in Python’s scikit-learn (GaussianMixture). The model was trained on a set of 60 high confidence variants curated from the Barth Syndrome Foundation Database. This included 23 pathogenic variants with reported increased MLCL/CL ratios, and 47 benign variants observed in unaffected hemizygous males. To guide model convergence, component means were initialized using the empirical mean LFC values of the pathogenic and benign training sets, providing biologically informed starting points for the Expectation-Maximization (EM) algorithm. The model was fit allowing unequal variances between components (covariance_type = ‘full’), and mixture weights were learned during training. The component with the lower mean LFC was designated as the pathogenic distribution. Following fitting, the trained GMM was applied to all 4,373 variants in the dataset to assign probability of pathogenicity (P_2_) to each variant, defined as the posterior probability of belonging to the pathogenic score distribution, using the predict_proba( ) function.

Model calibration was evaluated using five-fold cross-validation of the high-confidence training set, and an independent held-out variant set. For cross validation, the 60 high-confidence variants were partitioned into five folds while preserving the relative proportions of pathogenic and benign variants in each fold. In each iteration, four folds were used to fit the GMM, and the remaining fold was held out for evaluation. For each training fold, component means were re-estimated from the corresponding pathogenic and benign subsets and used to initialize a two-component GMM (covariance_type = ‘full’). After fitting, the component with the lower mean LFC was designated as pathogenic and posterior probabilities for variants in the held-out-fold were calculated from the fitted model. This process was repeated until every training-set variant had received an out-of-fold probability of pathogenicity from a model that had not been trained on that variant. Calibration was assessed using expected calibration error (ECE), calculated by dividing the out-of-fold probabilities into five equal-frequency bins and taking the sample-size weighted mean absolute difference between the mean predicted probability and observed pathogenic fraction in each bin.

For independent validation, the final GMM trained on high-confidence variants was evaluated on a separate held-out set of 112 variants that was excluded from model training. Variant annotations were obtained from our aggregated database including ClinVar, gnomAD and the Barth Syndrome Foundation Database. These variants lacked reported MLCL/CL ratios, lacked information on the sex of the individual in whom the variant was identified, or were identified in female patients, resulting in a validation set with greater potential for label uncertainty and noise than the high-confidence training set. ECE was calculated using the same five-bin quantile-based approach described above.

### Derivation of Odds of Pathogenicity and BS3/PS3 evidence strength

Probabilities of pathogenicity (P_2_) for each variant were converted to Odds of Pathogenicity (OddsPath) through the Bayesian framework previously described by Tavtigian *et al*^3,27^. OddsPath was calculated as:

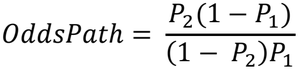

where P_1_ represents the prior probability of pathogenicity. Posterior probabilities were bounded between 1-10^-6^ prior to transformation to ensure numerical stability.

To assess the impact of prior probability of pathogenicity assumptions, OddsPath values were calculated using three different priors: (i) a literature-based prior of 0.1, established previously in other genes^14^, (ii) a gene-specific prior of 0.38 derived from curated clinical variant dataset (Table 1), and (iii) a prior of 0.69 estimated from AlphaMissense classifications.

Gene-specific and AlphaMissense-based priors were calculated as:

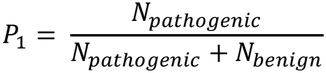

Where N_pathogenic_ represents the total number of variants classified as pathogenic/likely pathogenic in a given dataset, while N_benign_ is the total number of variants classified as benign/likely benign. The gene-specific datasets include aggregated variants from ClinVar, the BTHS foundation’s TAFAZZIN variants database and GnomAD (Table 1). The AlphaMissense dataset relies on pathogenicity scores, stratified using standard genome-wide cutoffs into likely benign and likely pathogenic categories (where pathogenicity scores of 0.00-0.34 = likely benign, and 0.565-1 = likely pathogenic). Specific values are as follows in Table 3.

**Table 3:** Deriving prior probability of pathogenicity.

| Dataset | N<sub>pathogenic</sub> | N<sub>benign</sub> | P<sub>1</sub> |
|---|---|---|---|
| Gene-specific | 83 | 137 | 0.38 |
| AlphaMissense | 3431 | 1562 | 0.69 |

PS3/BS3 evidence strengths were assigned to each variant, using OddsPath thresholds for values calculated with the gene-specic prior (P_1_ = 0.38). Specifically, OddsPath values ≥18.7, ≥4.3 and ≥2.08 were classified as PS3 Strong, PS3 Moderate and PS3 Supporting, respectively. Meanwhile, values ≤0.053, ≤0.23 and ≤0.48 were each classified as BS3 Strong, BS3 Moderate and BS3 Supporting. Variants with intermediate values were denoted as variants of uncertain significance (VUS).

