## Extended Data Figures for "High-resolution map of *TAFAZZIN* variant effects utilizing pooled CRISPR-Prime technology"

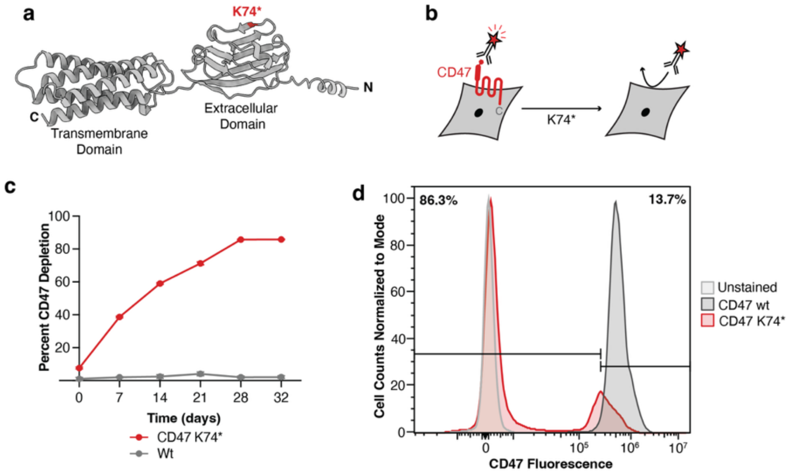



***EDF 1: Measuring Prime editing efficiencies through CD47 surface abundance.***
a, AlphaFold2-predicted structure of CD47, K74 is shown in red. b, Schematic of CD47 surface abundance assay. Fluorophore-conjugated anti-CD47 is used to detect surface abundance. Successful introduction of K74* causes loss of surface CD47, and therefore fluorescent signal. c, Percent surface CD47 depletion over time. Cells were infected with epegRNAs encoding either CD47 Lys74Ter (K74*) or CD47 wt. Surface CD47 abundance was measured every 7 days for 32 days through anti-CD47 immunostaining followed by flow cytometry. d, Representative anti-CD47 fluorescence after 32 days of editing shows CD47 depletion in 86.3% of cells.

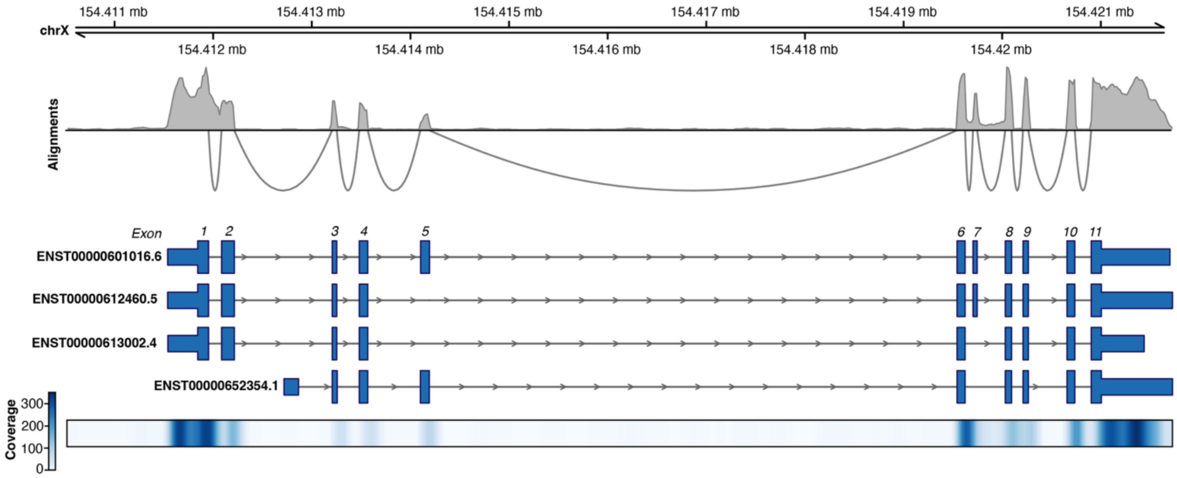



***EDF 2: Expression of TAFAZZIN isoforms in HAP1.***
RNA sequencing was performed previously for wild-type HAP1 cells (GEO sample number GSM8968831)[25], and aligned paired-end reads were used to examine isoform-level expression of TAFAZZIN. Transcript coverage and splicing was plotted using the Bioconductor package Gviz (v1.50)[50]. The alignment track shows read density as a histogram, and a Sashimi plot showing splice site usage. All exons are expressed, although exon 5 is included in roughly 50% of the reads, indicative of both exon5-included and –excluded isoforms being expressed.

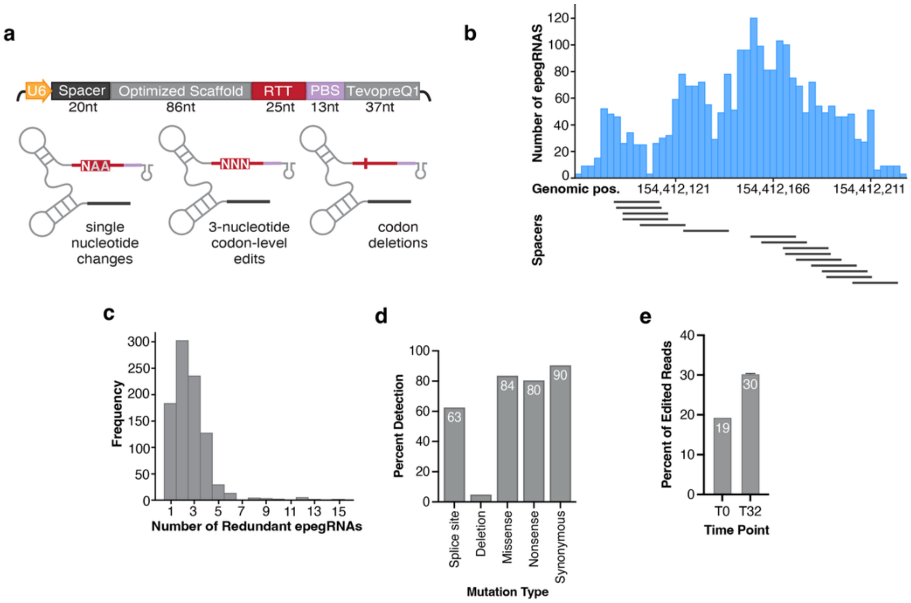


***EDF 3: Lentiviral pegRNA libraries targeting exon 2.***
a, Schematic of pegRNA construct design alongside types of edits encoded. These include: single nucleotide changes in one of the three positions for a given codon, three nucleotide whole-codon changes, and codon deletions. b, Top: Number of pegRNA constructs targeting each genomic position in TAFAZZIN exon 2 (mean = 50, max = 120, min = 3). Bottom: Location of spacers utilized in pegRNA design in TAZ exon 2. c. Distribution of individual constructs encoding the same amino acid change (redundant pegRNAs) in the exon 2 library. d, Detection of the designed mutation types in exon 2-edited cells after 32 days of editing. e, Percentage of edited reads (percent editing) at the beginning (T0) and end (T32) of the exon 2 screen.

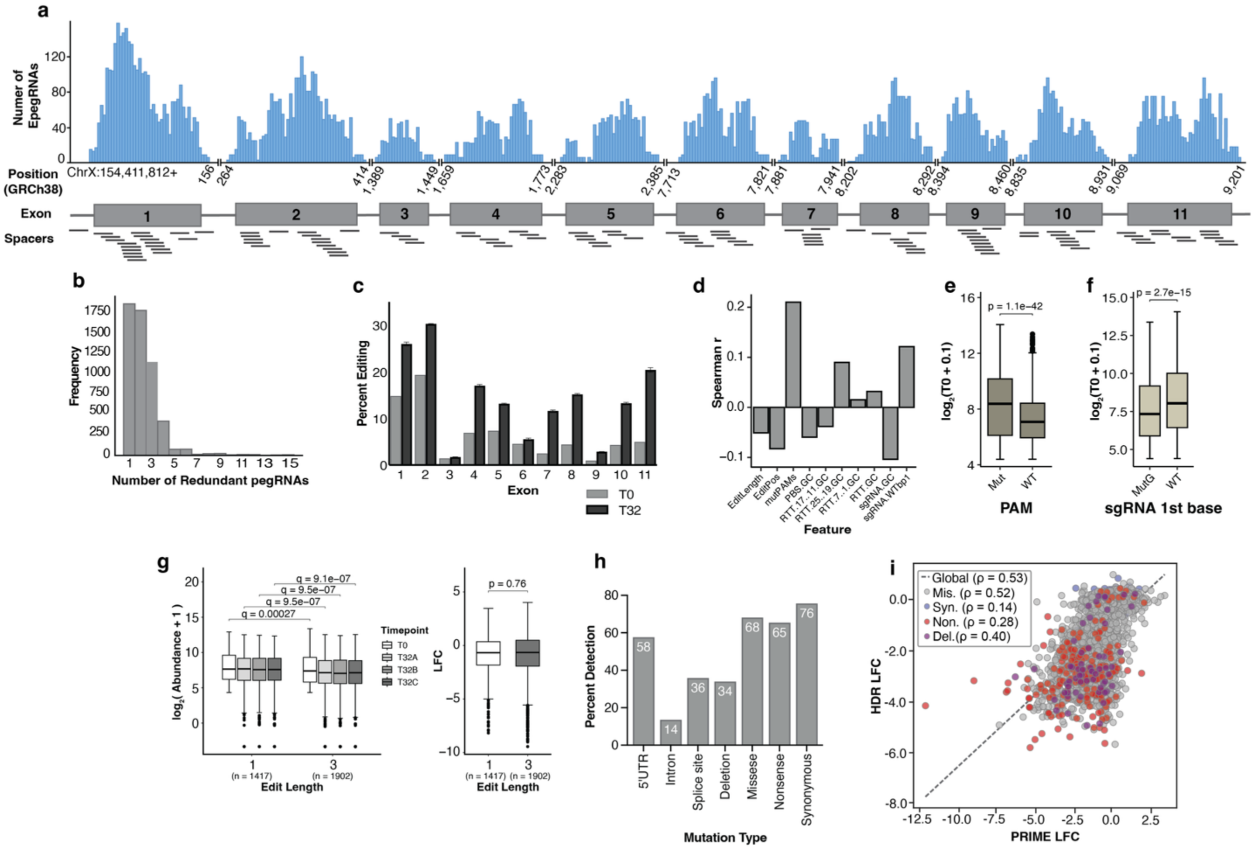


***EDF 4: Lentiviral pegRNA libraries targeting entire TAFAZZIN coding sequence.***

a, Top: Number of pegRNA constructs targeting each genomic position across the TAFAZZIN gene (mean = 35, max = 120, min = 3). Bottom: Location of spacers utilized in pegRNA design. b, Distribution of individual constructs encoding the same amino acid change (redundant pegRNAs) across all epegRNA libraries. c, Percentage of edited reads (percent editing) at the beginning (T0) and end (T32) of SPE screens targeting each exon. d, Coefficients derived from elastic net regression indicates strength and direction of each factors effect (x-axis) on editing outcome, as measured by T0 abundance. Positive coefficients improve edit installation, while negative coefficients suppress variant installation. e, Log2( T0 ) abundance (y-axis) as a function of whether the protospacer adjacent motif is mutated (Mut) or left wild-type (WT). f, Log2( T0 ) abundance (y-axis) as a function of whether the sgRNA has a mismatched ‘G’ in the first, PAM-distal position, or has a correctly matched base. g, Detection of the designed mutations in edited pools for all TAFAZZIN libraries after 32 days of editing per edit type, averaged across all exons.

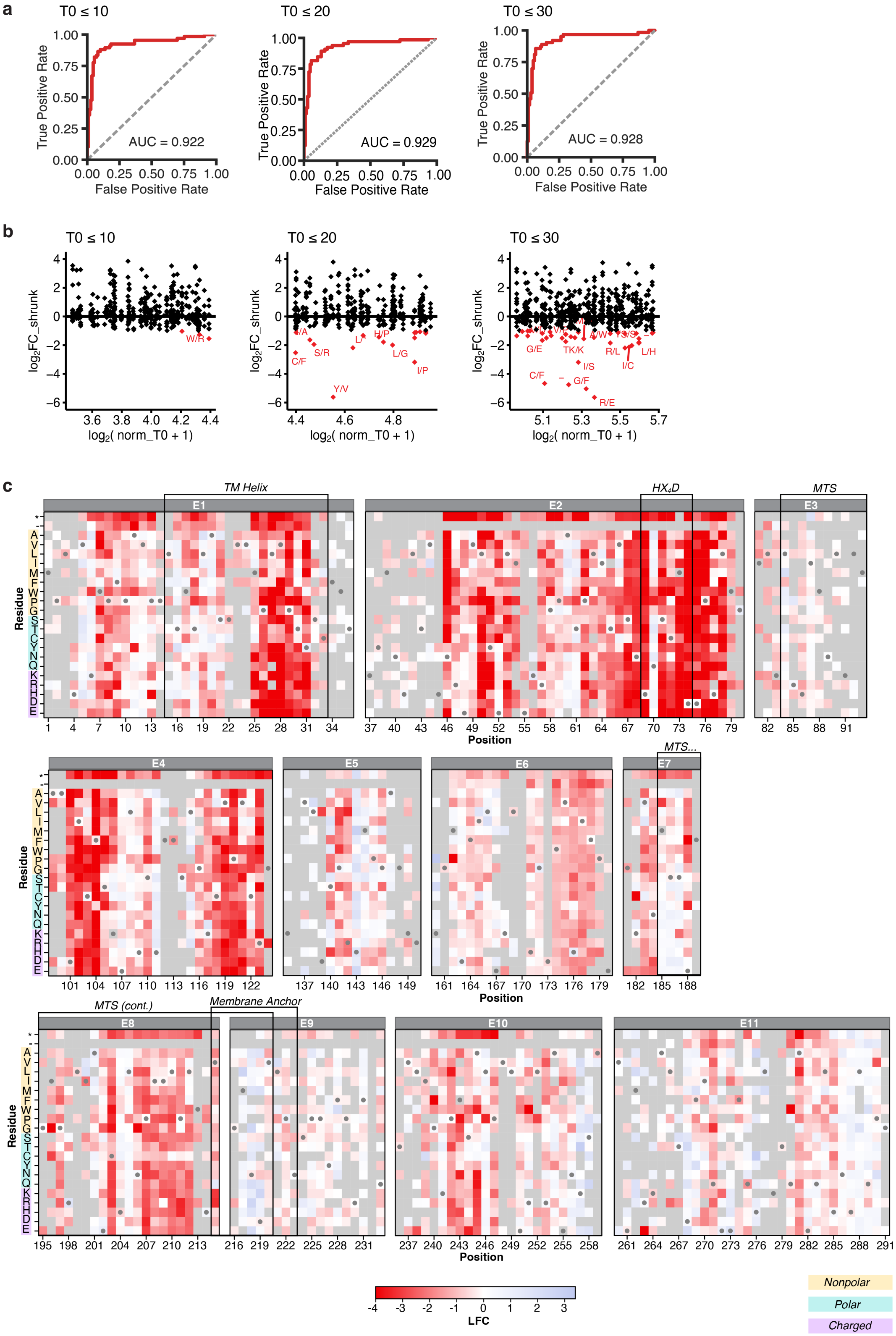

a
T0 ≤ 10
True Positive Rate
1.00 0.75 0.50 0.25 0.00
AUC = 0.922
0.00 0.25 0.50 0.75 1.00
False Positive Rate
T0 ≤ 20
True Positive Rate
1.00 0.75 0.50 0.25 0.00
AUC = 0.929
0.00 0.25 0.50 0.75 1.00
False Positive Rate
T0 ≤ 30
True Positive Rate
1.00 0.75 0.50 0.25 0.00
AUC = 0.928
0.00 0.25 0.50 0.75 1.00
False Positive Rate
b
T0 ≤ 10
$log_2$FC_shrunk
4 2 0 −2 −4 −6
W/R
3.6 3.8 4.0 4.2 4.4
$log_2$( norm_T0 + 1)
T0 ≤ 20
$log_2$FC_shrunk
4 2 0 −2 −4 −6
I/A
C/F
S/R
Y/V
L/*
H/P
L/G
I/P
4.4 4.6 4.8
$log_2$( norm_T0 + 1)
T0 ≤ 30
$log_2$FC_shrunk
4 2 0 −2 −4 −6
V/D
V/P
A/W
YS/S
–
G/E
TK/K
R/L
L/H
I/S
I/C
C/F
–
G/F
R/E
5.1 5.3 5.5 5.7
$log_2$( norm_T0 + 1)
c
TM Helix
$HX_4D$
MTS
E1
E2
E3
Residue
* - A V L I M F W P G S T C Y N Q K R H D E
1 4 7 10 13 16 19 22 25 28 31 34
37 40 43 46 49 52 55 58 61 64 67 70 73 76 79
82 85 88 91
Position
MTS...
E4
E5
E6
E7
Residue
* - A V L I M F W P G S T C Y N Q K R H D E
101 104 107 110 113 116 119 122
137 140 143 146 149
161 164 167 170 173 176 179
182 185 188
Position
MTS (cont.)
Membrane Anchor
E8
E9
E10
E11
Residue
* - A V L I M F W P G S T C Y N Q K R H D E
195 198 201 204 207 210 213
216 219 222 225 228 231
237 240 243 246 249 252 255 258
261 264 267 270 273 276 279 282 285 288 291
Position
-4 -3 -2 -1 0 1 2 3
LFC
Nonpolar
Polar
Charged

***EDF 5: Variant effect map of all TAFAZZIN exons (previous page).***

a, AUC analyses at different T0 thresholds. b, LFC analyses as a function of different T0 thresholds, c, Variant effect map for all TAFAZZIN coding variants based on endogenous-sequence-derived LFC. Exons shown as grey boxes. Annotated protein features are shown as black boxes. Samples color-coded according to LFC where depletion is shown in red and enrichment is shown in blue. Nonsense variants are shown as stars (*), and deletions are shown as dashes (-). Synonymous changes are displayed with a grey dot.

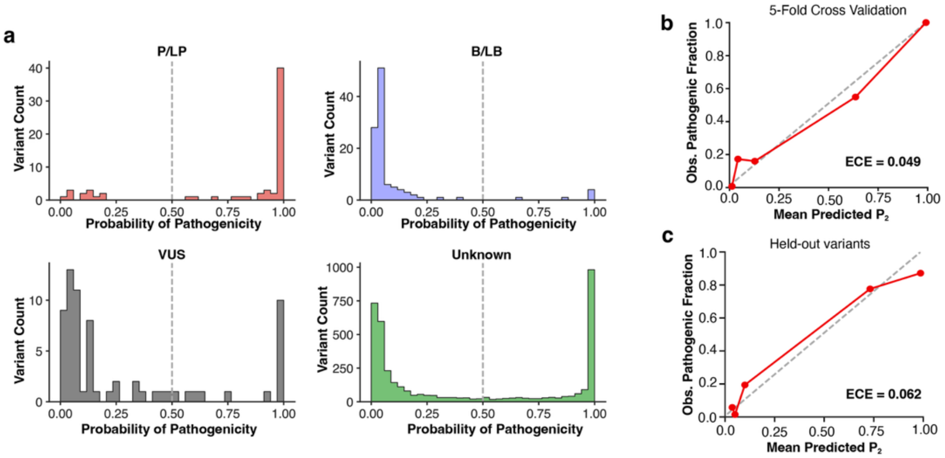


***EDF 6: Calibration of two-component GMM to derive probability of pathogenicity for each variant.***

a, Distribution of probability of pathogenicity assigned by a two-component GMM trained on 67 high-confidence TAZ variants for pathogenic/likely pathogenic (P/LP), benign/likely benign (B/LB), variants of uncertain significance (VUS), and previously uncharacterized variants (Unknown). P/LP and B/LB variants segregate to opposite ends of the distribution while VUS and uncharacterized variants span intermediate probabilities. b, Calibration plot comparing observed and predicted probability of pathogenicity (P2) across five equal-frequency bins of out-of-fold predictions from the high-confidence training set. Each point represents one probability bin (n= 13 variants per bin). The dashed line indicates perfect calibration. ECE, expected calibration error. c, Calibration plot comparing observed and predicted probability of pathogenicity (P2) across five equal-frequency binds of predictions for the independent held-out set. Each point represents one probability bin (n = 22 variants per bin). The dashed line indicates perfect calibration. ECE, expected calibration error.

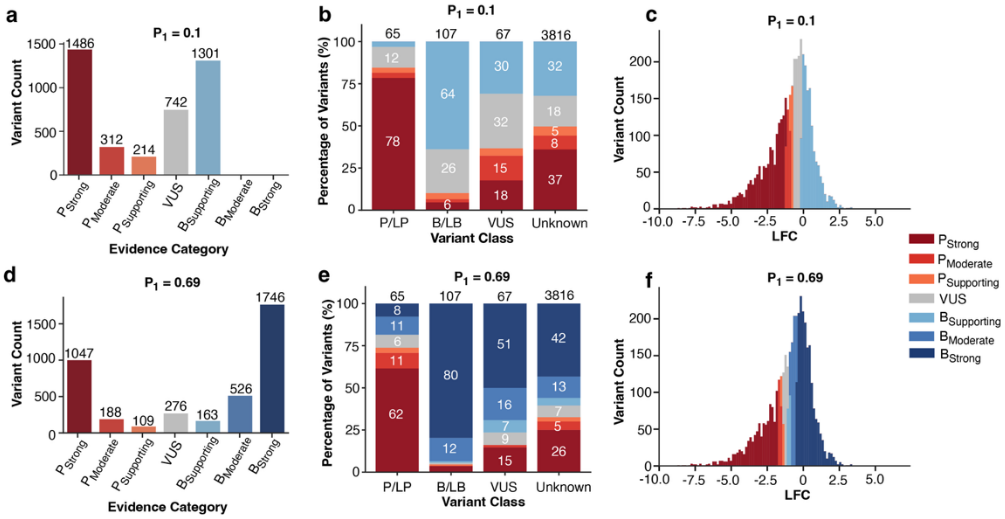


***EDF 7: Classification of TAFAZZIN variants using two different prior probabilities of pathogenicity.***

a, Number of variants in PS3/BS3 evidence strength categories, calculated with a prior probability of pathogenicity (P1) of 0.1. Strength categories include $PS3_{strong}$ ($P_{strong}$), $PS3_{moderate}$ ($P_{moderate}$), $PS3_{supporting}$ ($P_{supporting}$), $BS3_{strong}$ ($B_{strong}$), $BS3_{moderate}$ ($B_{moderate}$) and $BS3_{supporting}$ ($B_{supporting}$). b, Proportion of variants in each PS3/BS3 evidence strength categories per variant class for P1 = 0.1, including pathogenic/likely pathogenic (P/LP), benign/likely benign (B/LB), variant of uncertain significance (VUS), and previously uncharacterized variants (Unknown). c, Distribution of variant LFC colour-coded by PS3/BS3 evidence strength category, calculated for P1 = 0.1. d, Number of variants in PS3/BS3 evidence strength categories, calculated with a prior probability of pathogenicity (P1) of 0.69. Strength categories include $PS3_{strong}$ ($P_{strong}$), $PS3_{moderate}$ ($P_{moderate}$), $PS3_{supporting}$ ($P_{supporting}$), $BS3_{strong}$ ($B_{strong}$), $BS3_{moderate}$ ($B_{moderate}$) and $BS3_{supporting}$ ($B_{supporting}$). e, Proportion of variants in each PS3/BS3 evidence strength categories per variant class for P1 = 0.69, including pathogenic/likely pathogenic (P/LP), benign/likely benign (B/LB), variant of uncertain significance (VUS), and previously uncharacterized variants (Unknown). f, Distribution of variant LFC colour-coded by PS3/BS3 evidence strength category, calculated for P1 = 0.69.
